# Ancestral Tregs may have evolved before adaptive immunity in jawed vertebrates: a modeling study

**DOI:** 10.64898/2026.12.02.770888

**Authors:** Burcu Tepekule, Lucas Mathieu, Viktor Müller, Roger D. Kouyos, C. Jessica E. Metcalf

## Abstract

Regulatory T cells (Tregs) are essential for immune homeostasis, yet the selective pressures that drove their emergence remain unclear. We propose that Tregs were initially selected to prevent innate inflammation from becoming self-sustaining (autoinflammation). We explore this hypothesis using a mathematical model of mucosal innate immunity coupled to a minimal regulatory cell population (ancestral Tregs) responding to commensal and pathogenic signatures. We show that Treg-mediated suppression can help restore innate regulatory feedback mechanisms overwhelmed by severe injury, enabling recovery in cases that would otherwise lead to autoinflammation. This suppression also permits tissue to sustain stronger innate responses without aggravating epithelial damage, thereby improving pathogen control. These benefits increase gradually with improved antigen discrimination but depend critically on maintaining a stable regulatory phenotype under inflammation, identifying phenotypic stability as the key evolutionary innovation. Together, our results suggest that a dedicated regulatory lineage could have evolved before adaptive immunity emerged in jawed vertebrates, initially favored for preventing autoinflammation. Somatically diversified adaptive immunity could then have evolved in the presence of these ancestral Tregs, which were gradually co-opted to mitigate the risk of autoimmunity. This scenario resolves the problem of reciprocal evolutionary dependence of adaptive immunity and specific immunological tolerance in jawed vertebrates.

## Introduction

Regulatory T cells (Tregs) are essential for immune homeostasis, yet the selective pressures that drove their initial emergence remain unclear^1,2^. One prevailing hypothesis is that dominant tolerance, mediated by a dedicated lineage such as Tregs, was required for the evolution of “Darwinian” immunity ^3–5^—a form of adaptive immunity characterized by somatic receptor diversification and clonal selection^3^. Because receptor diversification inevitably generates self-reactive lymphocytes^6,7^, their clonal amplification without such regulation would pose a substantial threat of autoimmunity. However, this hypothesis creates a problem of reciprocal evolutionary dependence^3^: the safe clonal amplification of diversified lymphocytes appears to require dominant tolerance, while the selective advantage of dominant tolerance appears to depend on the very amplification it would regulate.

Another prevailing hypothesis suggests that Tregs coevolved with the microbiome, enabling primitive vertebrates to tolerate and benefit from a diversifying commensal community^8^. Although this hypothesis has substantial support in extant vertebrates^9–13^, it is unclear why managing a complex microbiome should have been a specifically vertebrate problem^3^, as the diversity of vertebrate microbiomes may equally well be an evolutionary consequence of dominant tolerance rather than its cause. A recent mathematical model similarly suggests that the humoral arm of Darwinian immunity could have evolved to manage a diverse, beneficial microbiota^14^, but treats regulation as a later elaboration rather than a prerequisite for its evolution.

Moreover, many invertebrates maintain complex microbiomes^15–17^, raising the question of whether Treg-mediated regulation could have offered sufficient additional benefit to favor its emergence. Bystander suppression of inflammation by Tregs can improve the habitability of the mucosal surface^12,18,19^, but does not directly translate antigen-specific Treg activation into antigen-specific control of microbial taxa and appears insufficient to maintain microbial diversity^20^. In contrast, antigen-specific regulation of luminal microbes can be achieved through Treg-mediated modulation of the antibody repertoire^20–22^, but the machinery enabling this refined control, including highly organized germinal centers, emerged much later in vertebrate evolution^23,24^. Thus, selection for greater microbiome complexity may have favored the subsequent elaboration of Tregs’ role in antibody-mediated regulation, but is less compelling as an explanation for their initial emergence.

We propose an alternative hypothesis: the first Tregs (ancestral Tregs) were selected neither to prevent autoimmunity nor to enable greater microbial complexity, but to prevent innate inflammatory responses from becoming self-sustaining (autoinflammation). This role addresses a fundamental ambiguity in inflammatory signaling – namely, the overlapping signaling pathways activated by direct microbial injury and collateral tissue damage inflicted by the innate immune system itself^25–27^. As we demonstrate using a mathematical model, this role could confer a selective advantage without refined antigen discrimination or antibody-mediated effector functions, and requires only two capacities: the ability to distinguish homeostatic from pathogenic signatures and the ability to preserve and act on this information despite ongoing inflammation. We elaborate on both below.

Although innate inflammatory activity is in principle coupled to pathogen burden through regulatory feedback mechanisms^28–31^, a reduction in this burden does not necessarily lead to the resolution of inflammation^32–34^. Damage-associated molecular patterns (DAMPs) released from cells injured by the immune response can sustain inflammation even as the pathogenic trigger wanes^25–27,35^. To prevent damage-driven inflammation from becoming self-sustaining, the innate immune system engages additional feedback mechanisms that downregulate its own inflammatory activity^28^. One such mechanism is efferocytosis—the recognition, engulfment and degradation of apoptotic cells by phagocytes, particularly macrophages^36^. The degradation of engulfed cells facilitates further efferocytosis and induces macrophage proliferation^37^, thereby limiting the ongoing release of DAMPs^36^. Moreover, metabolites from digested cells induce macrophage reprogramming and the subsequent secretion of anti-inflammatory and pro-resolving mediators^38^. Nevertheless, this regulatory mechanism can become overwhelmed when tissue damage exceeds the capacity for clearance and repair^36^, resulting in a self-sustaining feedback loop between tissue injury and innate immune activation ^26,27,31^. Such autoinflammatory pathologies include post-infectious inflammatory syndromes, inflammatory bowel disease, and persistent mucosal immune dysfunction following infection^35,39–41^. In these cases, innate immune activation pathways cannot reliably distinguish infection-induced tissue damage from damage caused by the immune response itself, and resolving this ambiguity requires additional sources of information.

Homeostatic antigens—such as self-peptides and commensal-derived molecules encountered constitutively at mucosal barriers^42–45^—may provide this missing information. The balance between pathogenic and homeostatic antigens shifts over the course of infection: the early phase is dominated by pathogenic signatures, whereas the local antigenic landscape gradually returns to its homeostatic state as the pathogen burden declines. This shift could therefore signal when inflammation should subside, provided the immune system can recognize it and respond accordingly.

Exploiting this shift requires some degree of antigen discrimination, a capacity that predates adaptive immunity. Invertebrates possess diverse immune receptor repertoires generated through alternative splicing, somatic diversification or germline variation^46–51^, and can mount highly specific innate immune responses^52–55^. The capacity to suppress immune responses is similarly ancient: innate responses are tightly regulated to balance effective parasite control against collateral tissue damage^56,57^ through negative feedback mechanisms, in which activating a pathway also induces its own downregulation^58–62^. Disrupting this feedback in *Drosophila*, or in zebrafish embryos (which have no functional adaptive immunity), increases mortality without increasing pathogen burden^58,63^. However, many of these regulatory mechanisms are tightly coupled to microbial recognition^58–62^, and may be insufficient when inflammation is sustained by immune-mediated tissue damage alone, although direct evidence for such pathogen-independent autoinflammation in invertebrates remains limited.

Vertebrates retain this pathway-level negative feedback, from lampreys to mammals^64–66^. Mammals additionally employ innate regulatory cell populations, including innate lymphoid cells (ILCs)^67–73^, myeloid-derived suppressor cells, and tolerogenic dendritic cells^74^. Despite this diversity, both invertebrate regulatory mechanisms and innate regulatory cell populations in vertebrates are contingent upon their local microenvironment. In invertebrates, this contingency is structural: antimicrobial signaling pathways induce their own negative regulators, whose expression therefore tracks pathway activity^58,60,62^. In vertebrates, the same contingency operates at the level of cell phenotype: ILCs can switch between effector phenotypes in response to environmental signals^75^, and their regulatory functions can be reversible^76^. Whether regulatory ILCs constitute a distinct lineage remains disputed^77^, as no lineage-defining transcription factor has been identified^78^, and current evidence points to regulatory plasticity across ILC subsets driven by microenvironmental cues rather than a stable, cell-intrinsic program^74,76^.

Foxp3⁺ Tregs present a sharp contrast. Sustained Foxp3 expression is indispensable for Treg identity and suppressive function^79^. Loss of Foxp3 expression can lead to autoimmunity even in Tregs with intact suppressive capacity *in vitro*^80^, whereas forced Foxp3 expression preserves regulatory function in human CAR-Tregs under otherwise destabilizing conditions^81^. This lineage commitment is stabilized epigenetically through demethylation of the Foxp3 locus^82^. The vast majority of Tregs retain their regulatory phenotype under inflammatory conditions^83–85^, and population-level stability is restored once inflammation resolves^86^. Thus, unlike innate regulatory populations with environmentally driven phenotypic plasticity, Tregs maintain a stable regulatory identity through a heritable epigenetic program and sustained Foxp3 expression.

We therefore argue that the key innovation of the first Tregs was neither antigen specificity nor regulatory capacity in isolation, but the coupling of modest antigen discrimination with a stable regulatory phenotype that resists inflammatory reprogramming—which only became possible once two rounds of vertebrate whole-genome duplication expanded the available gene-regulatory circuitry, including the Foxp paralogs^3,87^. This coupling allows information acquired under homeostatic conditions to persist alongside inflammatory signals, and actively guide immune responses rather than being subsumed by them. A cell bearing a germline-encoded or minimally diversified receptor—of the kind already available before or at the earliest stages of somatic diversification^50,51,88^—could associate a recurring set of homeostatic antigens with an inflammation-resistant suppressive function, and dampen innate immune responses as pathogenic signatures decline. This could confer an immediate fitness benefit by preventing damage-driven autoinflammation while minimally compromising early pathogen clearance.

To formalize this argument, we developed a dynamical model of the mucosal immune response capturing the core feedback mechanisms between epithelial integrity, innate immune activation, and Treg-mediated suppression (Fig. 1). The model is initialized with a specified luminal microbial load and level of epithelial injury, with microbes translocating into the lamina propria at a rate proportional to the fraction of injured epithelial cells. Microbes in the lamina propria release microbe-associated molecular patterns (MAMPs) that, together with DAMPs released from the damaged epithelium, generate a cumulative danger signal driving macrophage activation^25,89^. Innate effectors in our model do not distinguish between commensals and pathogens, as both elicit danger signals through shared MAMPs^89^. However, only pathogens replicate and damage the epithelium from the basolateral side, whereas commensals do neither and their luminal pool is held constant.

**Figure 1.**
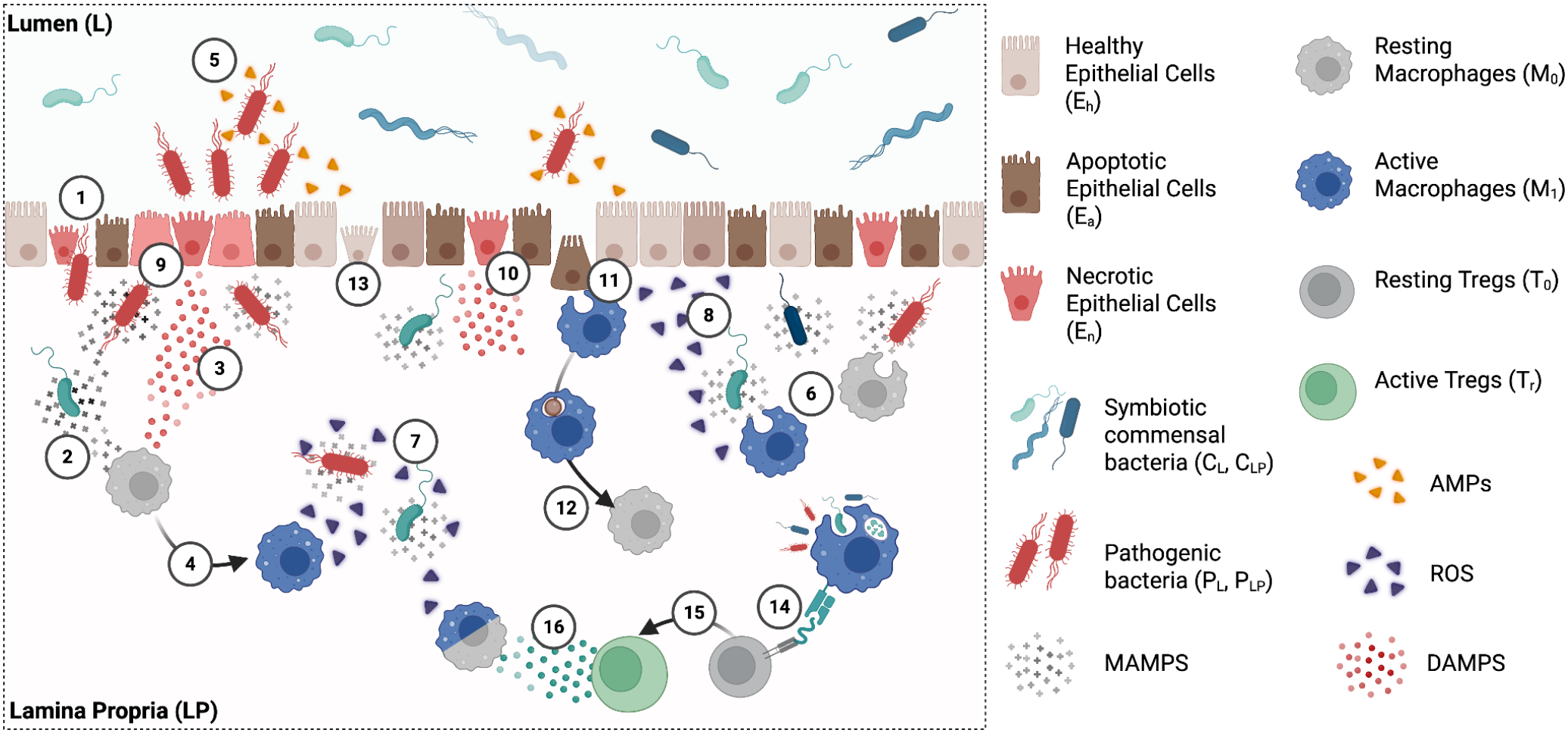
Diagram illustrating the mathematical model. Our model describes two compartments, the gut lumen (L) and the lamina propria (LP), separated by epithelial cells. **1)** Luminal symbiotic commensals (C_L_) and pathogens (P_L_) translocate to the LP at a rate proportional to the injured fraction of the epithelium, defined as, (1−E_h_/K_E_), where E_h_ denotes the current number of healthy epithelial cells and K_E_ denotes the number of healthy epithelial cells in a fully intact epithelium. **2)** LP microbes (C_LP_, P_LP_) release MAMPs that contribute to danger signals, **3)** alongside DAMPs released by necrotic epithelial cells. **4)** Danger signals drive resting macrophages (M_0_) to their active phenotype (M_1_). **5)** Danger signals also proxy the degree of luminal inflammation, contributing to Anti-Microbial Peptide (AMP)-mediated killing of luminal pathogens. **6)** Resting and activated macrophages clear microbes in the LP. **7)** Activated macrophages produce reactive oxygen species (ROS), which augment microbial clearance in the LP but also **8)** cause collateral damage to healthy epithelial cells, progressing them into an apoptotic state. **9)** Pathogens in the LP injure the epithelium from the basolateral side, progressing them into a necrotic state. **10)** Apoptotic cells move to secondary necrosis unless **11)** cleared by macrophages. **12)** Efferocytosis of apoptotic cells deactivates inflammatory macrophages (M_1_), returning them to the resting state (M_0_) to avoid further collateral damage. **13)** Epithelial cells regenerate a fixed rate constant, with regeneration proportional to epithelial injury. **14)** Activated macrophages present microbial antigens to resting Tregs (T_0_). **15)** Treg activation probability is proportional to the commensal fraction among total LP microbes, reflecting the hypothesis that Tregs are selectively triggered when the microbial signature is commensal-dominant. Activated Tregs go back to their resting state at a certain rate. **16)** Active Tregs (T_r_) secrete suppression signals (S) that deactivate M_1_. This Treg-mediated suppression completes a negative feedback loop, dampening macrophage activation as the infection is brought under control. All secreted molecules decay at their own constant rate.

Activated macrophages clear pathogens in the lamina propria by direct engulfment and by producing cytotoxic effector molecules that act both within phagosomes and in the surrounding tissue^28,90,91^. Reactive oxygen species (ROS) are among the best-characterized of these effectors^91^, and we use ROS here as shorthand for this broad, non-specific antimicrobial response. In our model, ROS production per activated macrophage determines the “aggressiveness” of the innate immune response. While killing microbes, ROS also damage the epithelium, promoting further microbial translocation and macrophage activation^92,93^. Tissue injury and innate immune activation therefore reinforce each other, and can persist even after pathogen clearance^33^.

As described above, macrophages can counteract this reinforcement through efferocytosis, limiting inflammation and collateral tissue damage. In our model, engulfment of apoptotic cells induces macrophages to transition from an inflammatory (M_1_) to a resting (M_0_) state, in which they continue efferocytosis at the same rate, engulf microbes at a lower rate, and no longer produce ROS. Although the pathways leading to apoptosis and necrosis overlap in reality^94,95^, we assume that apoptosis is induced exclusively by ROS and necrosis primarily by pathogens, providing macrophages with the clearest possible signal to distinguish immune-mediated from pathogen-induced damage. Any additional benefit of Treg-mediated suppression is therefore evaluated against a best-case scenario for innate regulation. As apoptotic cells and necrotic debris accumulate, efferocytosis efficiency declines, and uncleared apoptotic cells undergo secondary necrosis, contributing to the same pool of necrotic debris produced by pathogen-induced damage. Immune-mediated damage then becomes indistinguishable from pathogen-induced damage, and efferocytosis is “overwhelmed”.

Beyond their suppressive function, Tregs in our model are given only two capacities: distinguishing homeostatic from pathogenic antigens, and maintaining their suppressive phenotype under inflammatory conditions. Each is implemented as a tunable parameter. They do not, however, have the capacity for clonal expansion or coordination with other components of the adaptive arm of vertebrate immunity. The total Treg population remains constant, with no proliferation or recruitment, while the fraction of active Tregs can change. Activated macrophages present both pathogenic and homeostatic antigens to resting Tregs, whose activation rate depends on the relative rates at which the two are presented. Therefore, Tregs respond to shifts in the relative abundance of commensals and pathogens rather than to the absolute abundance of either. When activated, Tregs secrete suppression signals (e.g. IL-10) that deactivate inflammatory macrophages^96–98^, reducing ROS production and thereby indirectly facilitating epithelial recovery. In the baseline model, activated Tregs revert to the resting state at a constant intrinsic rate. We also explore the case where phenotypic stability cannot be sustained indefinitely under inflammation, so that the rate of Treg deactivation increases in proportion to the danger signals. Although in reality reversible deactivation differs from the loss of regulatory lineage identity^82,86^, both result in a loss of suppressive function with similar functional consequences.

Our analysis shows that a Treg population with this minimal set of mechanistic capabilities can confer a selective advantage by preventing autoinflammation when efferocytosis-driven regulation alone is insufficient. Moreover, because Treg activation is timed by the antigenic landscape, suppression builds only as pathogens are cleared and homeostatic signatures begin to dominate, leaving the early innate response largely intact. Thus, Tregs allow the host to mount more aggressive innate responses without aggravating tissue injury, enabling the clearance of infections that would otherwise persist. Finally, we identify phenotypic stability, rather than refined antigen discrimination, as the primary constraint on Treg efficacy, supporting our hypothesis that the key evolutionary innovation was the acquisition of a regulatory phenotype resistant to inflammatory reprogramming. Overall, we propose an alternative hypothesis for the origin of Tregs and, uniquely among the competing hypotheses, support it with a mathematical model. Although Tregs have been modeled extensively as components of the contemporary vertebrate immune system^99–102^, our framework allows us to reason forward from a putative ancestral state rather than infer their function from the elaborate roles they perform today, after roughly half a billion years of vertebrate immune evolution.

## Results

### Efferocytosis-driven macrophage regulation improves epithelial health at the cost of pathogen persistence

We first investigate the effect of efferocytosis-driven macrophage regulation on preventing autoinflammation. In our model, both the activated (M_1_) and resting (M_0_) macrophages clear apoptotic cells (E_a_) and necrotic epithelial debris (E_n_), and the clearance rate per macrophage is set by the total debris load (E_a_+E_n_) relative to a half-saturation load K_g_ (see Methods, Eqn. 1.1). This rate remains close to its maximum at low debris loads but declines steeply toward a lower limit as the load approaches and exceeds K_g_, representing the progressive loss of clearance capacity under excessive debris load (overwhelmed efferocytosis). Only the engulfment of apoptotic cells induces macrophages to transition from an activated to a resting state, establishing a negative feedback loop between collateral tissue damage and macrophage activation.

To isolate the effects of this regulatory feedback, we run our model with and without efferocytosis-driven regulation across various parameter sets representing sterile (tissue injury without pathogens) and pathogenic insults, while keeping debris clearance intact. We then examine how the steady-state levels of activated macrophages (M_1_), healthy epithelial cells (E_h_), and pathogens in the lamina propria (P_LP_) depend on the initial severity of epithelial injury. Epithelial injury is defined as the difference between the maximum and current levels of epithelial health. We represent initial epithelial injury as necrotic debris, such that lower values of initial epithelial health E_h_(0) correspond to higher initial necrotic loads E_n_(0), and vice versa. Fig. 2A shows simulation results for a representative sterile parameter set.

**Figure 2.**
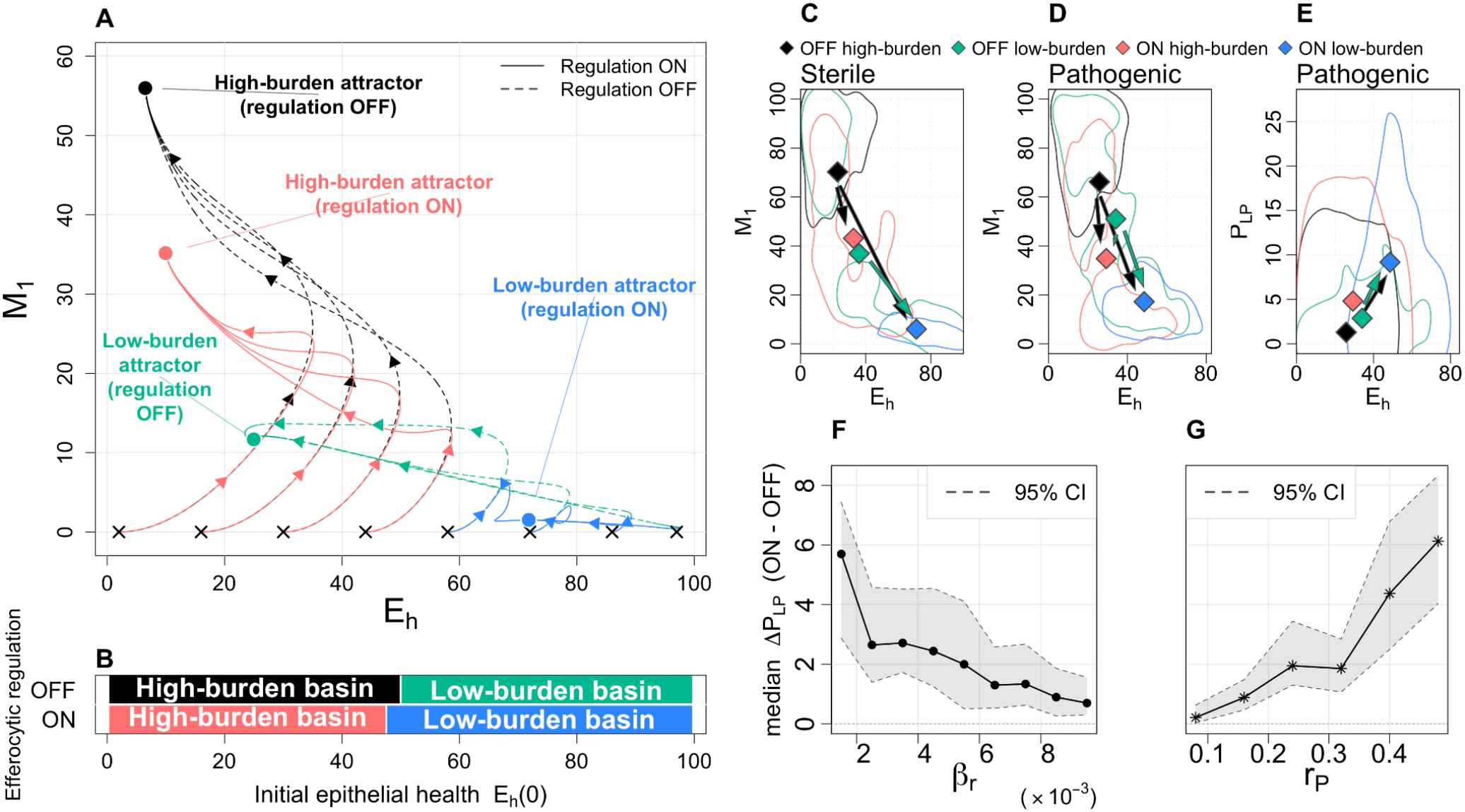
Efferocytosis-driven macrophage regulation can prevent autoinflammation but trades epithelial health for pathogen control. **(A)** Trajectories in the epithelial health/activated macrophage (E_h_, M_1_) plane of one representative sterile (no pathogens, r_P_=0) system, integrated from eight initial values of epithelial health E_h_(0)={2, 16, 30, 44, 58, 72, 86, 97} (black crosses on the horizontal axis). Solid lines, regulation intact (Regulation ON); dashed lines, disabled (Regulation OFF). Arrowheads indicate direction of motion, color the attractor each trajectory reaches, shown as filled circles (blue; E_h_=71.8, M_1_=1.5, red; E_h_=9.9, M_1_=35.2, green; E_h_=25.0, M_1_=11.7, black; E_h_=6.5, M_1_=56.0). With Regulation OFF, all initial conditions converge to an attractor where the epithelium is largely destroyed; with Regulation ON a low-burden (blue) attractor of low M_1_ and high E_h_ also becomes reachable. **(B)** Corresponding basins of attraction for 80 equally spaced values of E_h_(0)∈[1,99], showing the basin boundary in both arms. **(C-E)** Attractors of all bistable parameter sets, comparing Regulation ON and OFF. **(C)** Sterile, M_1_ against E_h_ (2,537 parameter sets); **(D)** pathogenic, M_1_ against E_h_ (3,294 parameter sets); **(E)** the same pathogenic parameter sets as (D), P_LP_ against E_h_. Regulation OFF high-burden (black) and low-burden (green), and Regulation ON high-burden (red) and low-burden (blue), are drawn as contour lines enclosing 60% of each group, restricted to the density island containing that group’s median. Filled diamonds mark the median of each group, and arrows run from each Regulation OFF median to each Regulation ON median, showing how the feedback shifts the steady-state values of E_h_, M_1_ and P_LP_. **(F, G)** Effect of efferocytosis-driven regulation on steady-state lamina-propria pathogen load P_LP_, ΔP_LP_=P_LP_^ON^-P_LP_^OFF^, for the 1,649 pathogenic parameter sets that are bistable, shown across **(F)** activated macrophage ROS production rate (β_r_) and **(G)** pathogen replication rate (r_P_); shaded bands reflect 95% percentile intervals from 400 subsamples drawn with replacement across the full set of parameters with even representation across β_r_ and r_P_ values, respectively (see Methods).

Without efferocytosis-driven regulation, simulations converge either to a single steady state regardless of initial epithelial injury (monostability), or to one of two steady states depending on E_h_(0) (bistability along the E_h_(0) axis). In the sterile example of Fig. 2A, trajectories starting from eight different levels of E_h_(0) converge to one of two steady states, at E_h_=6.5 and E_h_=25.0, both corresponding to a largely destroyed epithelium. With efferocytosis-driven regulation, four of the eight trajectories converge to an attractor characterized by substantial epithelial recovery and minimal macrophage activation (‘low-burden attractor’), while the remaining four converge to a damaged state similar to that observed without efferocytosis-driven regulation (‘high-burden attractor’). Throughout, we quantify the total burden of an attractor by combining the two costs the host pays: the epithelial injury and the pathogen load in the lamina propria, formulated as 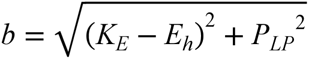, where K_E_ denotes the number of healthy epithelial cells in a fully intact epithelium (Extended Data Table 1). Since K_E_ and the pathogen carrying capacity in the lamina propria are set to the same numerical value (Extended Data Table 1), both components enter the total burden without further normalization. Regardless of the absolute values of E_h_ and P_LP_, bistable systems always have one high- and one low-burden attractor, even when both correspond to a chronically injured epithelium, as in the absence of efferocytosis-driven regulation in Fig. 2A.

Scanning E_h_(0) over its full range locates a single basin boundary (separatrix)^1^, the critical level of injury separating two basins of attraction, each comprising the E_h_(0) values that converge to their corresponding attractor (Fig. 2B). In Fig. 2A, the separatrix is lower with regulation than without, allowing the low-burden attractor to be reached from a more severely injured epithelium. Moreover, crossing the separatrix leads to substantial epithelial recovery with regulation (E_h_=71.8), but merely to a less severe state of chronic injury without it (E_h_=25.0). Indeed, in 98.5% of sterile parameter sets that are bistable with regulation, both regulated attractors have higher epithelial health and lower macrophage activation than their unregulated counterparts (Fig. 2C). In the remaining sets, outcomes tie at one or more E_h_(0) values, but regulation never increases the total burden of the resulting attractor.

In pathogenic parameter sets (tissue injury with infection), regulation reduces macrophage activation in almost all cases (99.5%) and improves epithelial health in most (69.9%) (Fig. 2D). In the remaining 30.1% of parameter sets, epithelial health falls below the unregulated level at one or more initial injury levels. More importantly, pathogen load at the regulated attractor is almost always equal to or higher than at its unregulated counterpart (97.7%), and is equal only when both systems clear the pathogen entirely (Fig. 2E), indicating that the improvement in epithelial health typically comes at the cost of residual pathogen persistence. In the remaining parameter sets (2.3%), regulation reduces both costs simultaneously. The increase in pathogen load declines with increasing ROS production rate (Fig. 2F) and rises overall with increasing pathogen growth rate (Fig. 2G). Both trends reflect how regulation, by reducing macrophage activation, also reduces pathogen clearance capacity at both attractors. The effect is smallest when the ROS production rate is high and greatest when pathogens replicate rapidly.

### Tregs can improve infection outcomes and expand the range of recoverable injuries by preventing autoinflammation

We next examine how ancestral Tregs change the behavior of a system with efferocytosis-driven regulation already in place. We focus on bistable parameter sets in which innate regulation alone allows the low-burden attractor to be reached following milder but not more severe injuries (see Methods). This provides an evolutionarily plausible starting point by selecting “hosts” whose innate regulation is sufficiently effective to ensure survival but sufficiently limited for additional regulation to confer a selective advantage. For each parameter set, we integrate the system from 11 levels of E_h_(0) with and without Tregs and compare the total burden at the low-burden attractor (see Methods). We classify parameter sets as “Treg-help” if Tregs reduce the burden by more than one unit, “Treg-harm” if they increase it by more than one unit, and “Treg-neutral” otherwise.

In the sterile branch, parameter sets either remain bistable with Tregs or become monostable. Figs. 3A and 3B illustrate these two cases in the (E_h_, M_1_) plane, comparing trajectories with and without Tregs. In Fig. 3A, Tregs shift both attractors and the basin boundary along the E_h_(0) axis, whereas in Fig. 3B, the high-burden attractor disappears, making recovery independent of E_h_(0). In both cases, Tregs either leave epithelial health unchanged (Treg-neutral) or improve it (Treg-help) at every attractor, with no cases of Treg-harm (Extended Data Figs. 1A, 1B). When the system remains bistable with Tregs, epithelial health improves by a median of 4.9 units at the low-burden attractor and 12.8 units at the high-burden attractor, making the chronic outcome itself less severe. When only the low-burden attractor remains, epithelial health is higher than at either attractor without Tregs, with median improvements of 13 and 51 units relative to the low- and high-burden attractors, respectively.

**Figure 3.**
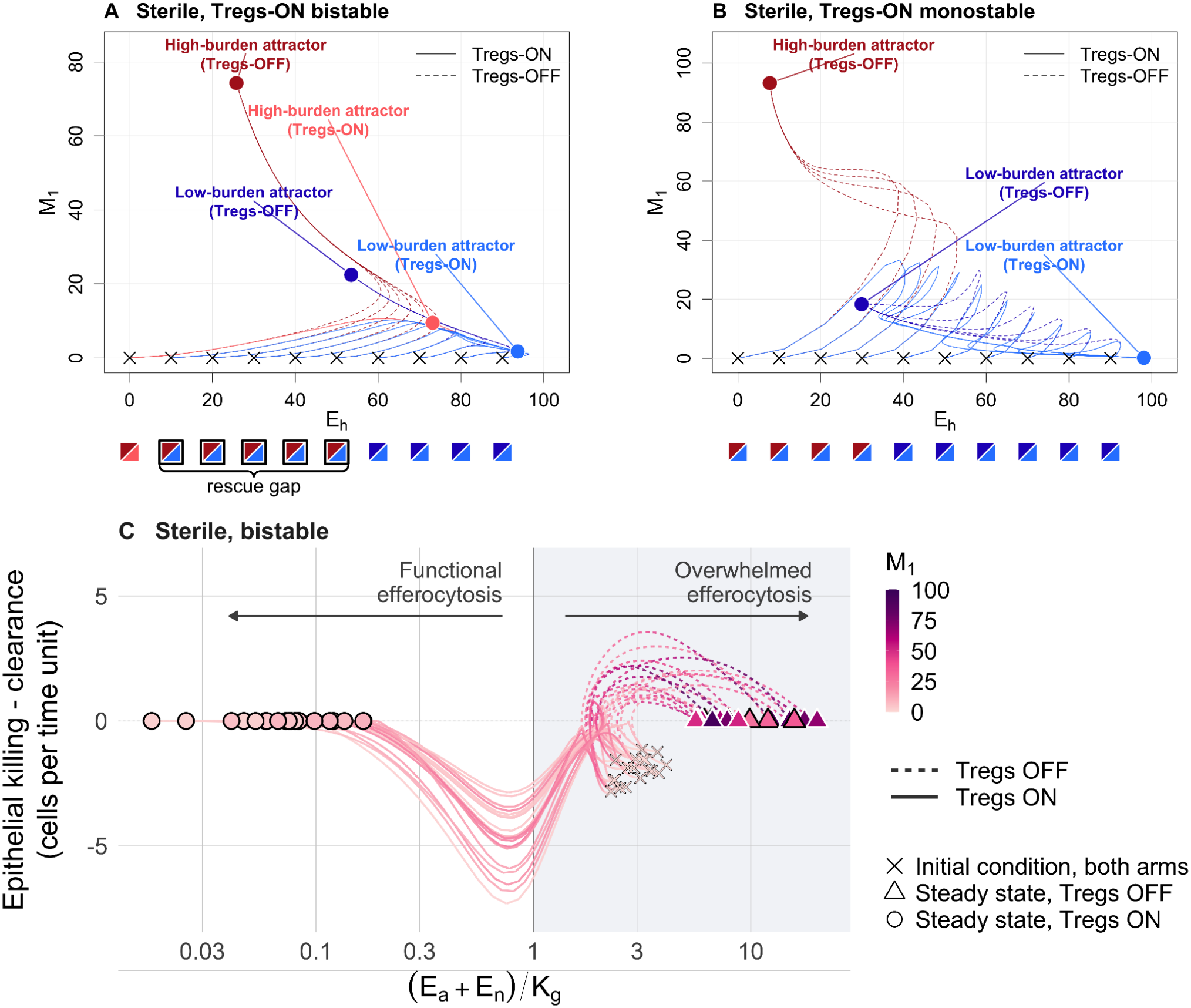
Tregs lower the total burden of both attractors, widen the range of injury from which the epithelium recovers, and allow overwhelmed efferocytosis to recover. Phase portraits of **(A)** a bistable and **(B)** a monostable sterile (r_P_=0) Treg-help parameter set, drawn in the (E_h_, M_1_) plane. Trajectories are integrated from ten initial values of E_h_(0)={0, 10, 20, …, 80, 90} (black crosses). Solid lines, Tregs intact (Tregs-ON); dashed lines, Tregs disabled (Tregs-OFF). Line color indicates the attractor each trajectory reaches, and filled circles the attractors themselves (blue, low-burden; red, high-burden; darker shades for Tregs OFF). Under each initial condition is a small square: the upper-left half is the attractor reached with Tregs-OFF and the lower-right half the attractor reached with Tregs-ON. In **(A)**, a black outline marks the initial conditions inside the ‘rescue gap’. **(C)** The balance between epithelial killing and debris clearance for 20 randomly selected sterile parameter sets that are bistable both with Tregs (Tregs-ON) and without Tregs (Tregs-OFF), restricted to the Treg-help class and to a rescue gap of at least 5. Each pair of trajectories starts at the same initial condition inside the rescue gap (crosses); each is then integrated to its steady state (triangles without Tregs, circles with Tregs). The x axis is total debris (E_a_+E_n_) relative to half-saturation load K_g_ (log scale). The y axis is the rate of change in the total debris, d(E_a_+E_n_)/dt, formulated as epithelial killing minus clearance. Trajectories are colored by the abundance of activated macrophages M_1_. Shading marks overwhelmed efferocytosis ((E_a_+E_n_)>K_g_) and the unshaded region marks functional efferocytosis ((E_a_+E_n_)<K_g_). Without Tregs, every trajectory converges to its steady state with overwhelmed efferocytosis. With Tregs, every trajectory passes through a phase of negative d(E_a_+E_n_)/dt in which debris clearance exceeds epithelial killing by enough to carry (E_a_+E_n_)/K_g_ below 1, allowing efferocytosis to recover. The pathogenic branch of all three panels is shown in Extended Data Fig. 2, and the parameter sets in which the Tregs-ON system is monostable in Extended Data Fig. 3.

Similarly, Treg-help cases in the pathogenic branch either remain bistable or become monostable with Tregs (Extended Data Figs. 2A, 2B). In both cases, Tregs improve epithelial health in every parameter set, usually at the expense of pathogen control, although in about 4% of cases Tregs reduce both costs simultaneously (Extended Data Figs. 1D, 1E). When the system remains bistable (becomes monostable), epithelial health improves by a median of 4.8 (12) and 9.6 (41) units relative to the low- and high-burden attractors without Tregs, respectively, with corresponding median changes in pathogen load of 0.5 (2.8) and 0.0 (4.4) units. Given that epithelial health and pathogen load are measured on the same numerical scale, the gains in epithelial health substantially exceed the cost of reduced pathogen control.

Beyond improving attractor values, Tregs can widen the range of initial injuries from which the system reaches the low-burden attractor (Fig. 3A, Extended Data Fig. 2A). We refer to this widening as the “rescue gap”. Within the Treg-help class, a positive rescue gap occurs in 69% of sterile and 41% of pathogenic parameter sets, reaching a maximum of 48.6 and 33.3 units of initial epithelial health, respectively (Extended Data Figs. 1C, 1F). Since a fully intact epithelium corresponds to 100 units (Extended Data Table 1), Tregs can increase the tolerable initial injury by nearly half the total epithelial barrier. In the remaining parameter sets where the rescue gap is zero, the benefit of Tregs lies mainly in improving the attractor values. Moreover, widening of the resolving basin is not confined to the E_h_(0) axis. Locating the basin boundary along each state variable separately shows that Tregs widen the basin along all axes. This extra displacement correlates with the rescue gap and persists during convergence, as discussed further in Supplementary Note *“Tregs provide lasting resilience against diverse forms of perturbation”*.

How do Tregs confer their benefit? Since the total macrophage population is fixed and both resting and activated macrophages clear epithelial debris at the same rate, Tregs cannot directly affect debris clearance by suppressing macrophages. However, they can indirectly restore the efficiency of efferocytosis. As the total debris load (E_a_+E_n_) approaches and exceeds the half-saturation load K_g_, per-macrophage clearance declines sharply (see Methods). By reducing debris production, Tregs allow the debris load to fall to levels at which efferocytosis becomes effective again, breaking the positive feedback between epithelial damage and macrophage activation.

Fig. 3C (sterile branch) and Extended Data Fig. 2C (pathogenic branch) illustrate this mechanism by tracking the balance between epithelial killing and debris clearance. Efferocytosis is initially overwhelmed, with debris loads of approximately three (two) times the half-saturation load K_g_ in the sterile (pathogenic) branch. Without Tregs, the debris load briefly declines to roughly twice K_g_ before rising to approximately ten (seven) times K_g_, sustaining the autoinflammatory feedback (dashed lines). Note that even transient entry into the region of functional efferocytosis does not guarantee convergence to the attractor within that region (Extended Data Fig. 2C). With Tregs, peak macrophage activation during the overwhelmed phase is a median 4.0 (2.5) times lower in the sterile (pathogenic) branch, and the maximum rate of net debris removal is a median 2.4 times higher. This allows the debris load to fall below K_g_, restoring efferocytosis-driven regulation (solid lines in Fig. 3C, Extended Data Fig. 2C). The same sequence of events holds in systems that become monostable with Tregs (Extended Data Fig. 3). As with efferocytosis-driven regulation, Treg benefit comes at the cost of pathogen control. Although peak pathogen load is unchanged (26% of carrying capacity), sterilization of the lamina propria is less frequent with Tregs than without (23% vs. 71%).

### With Tregs, the tissue can afford more aggressive innate immune responses to clear the pathogen

A more aggressive innate response improves pathogen control at the expense of tissue health, and this trade-off becomes increasingly costly to the epithelium as pathogens replicate more rapidly (Extended Data Fig. 4), raising the risk of autoinflammation. Our results so far suggest that ancestral Tregs can prevent autoinflammation by restoring efferocytosis, but at the cost of pathogen control. However, we have evaluated this trade-off at a fixed level of innate aggression (β_r_), which is itself a trait subject to selection. The question is therefore not what Tregs do at a fixed level of aggression, but how much stronger an innate response they may permit without aggravating tissue damage.

To test this, we first compare cumulative epithelial damage with and without Tregs at the same level of innate aggression (β_r_). Damage is accumulated over a common “matching window”, defined by the longer of the two systems’ convergence times to avoid arbitrarily large steady-state contributions. We select simulations (one parameter set at one E_h_(0) level) in which Tregs reduce cumulative damage by at least 5%. For each selected simulation, we determine the level of innate aggression β_r_^*^ at which the system with Tregs sustains the same cumulative epithelial damage as the system without Tregs at β_r_. We then compare the two systems at this “matched” damage, i.e., the Tregs-OFF system at β_r_ and the Tregs-ON system at β_r_^*^.

At matched damage, the system with Tregs always sustains a higher ROS production rate, with a median βr*/βr of 1.9 (Fig. 4A). Importantly, the timing of Treg-mediated suppression allows the system to benefit from this additional aggression during the acute phase of infection. Since the microenvironment is initially dominated by pathogenic antigens, Treg-mediated suppression becomes effective only after the first pathogen peak (Fig. 4B), leading to virtually identical dynamics with and without Tregs at the same β_r_ until then. Increasing β_r_ therefore strengthens the innate response during the early phase of rapid pathogen replication, resulting in a consistently lower first peak of pathogen load (median reduction of 12%) with Tregs at β_r_* than without Tregs at β_r_ (Extended Data Fig. 5).

**Figure 4.**
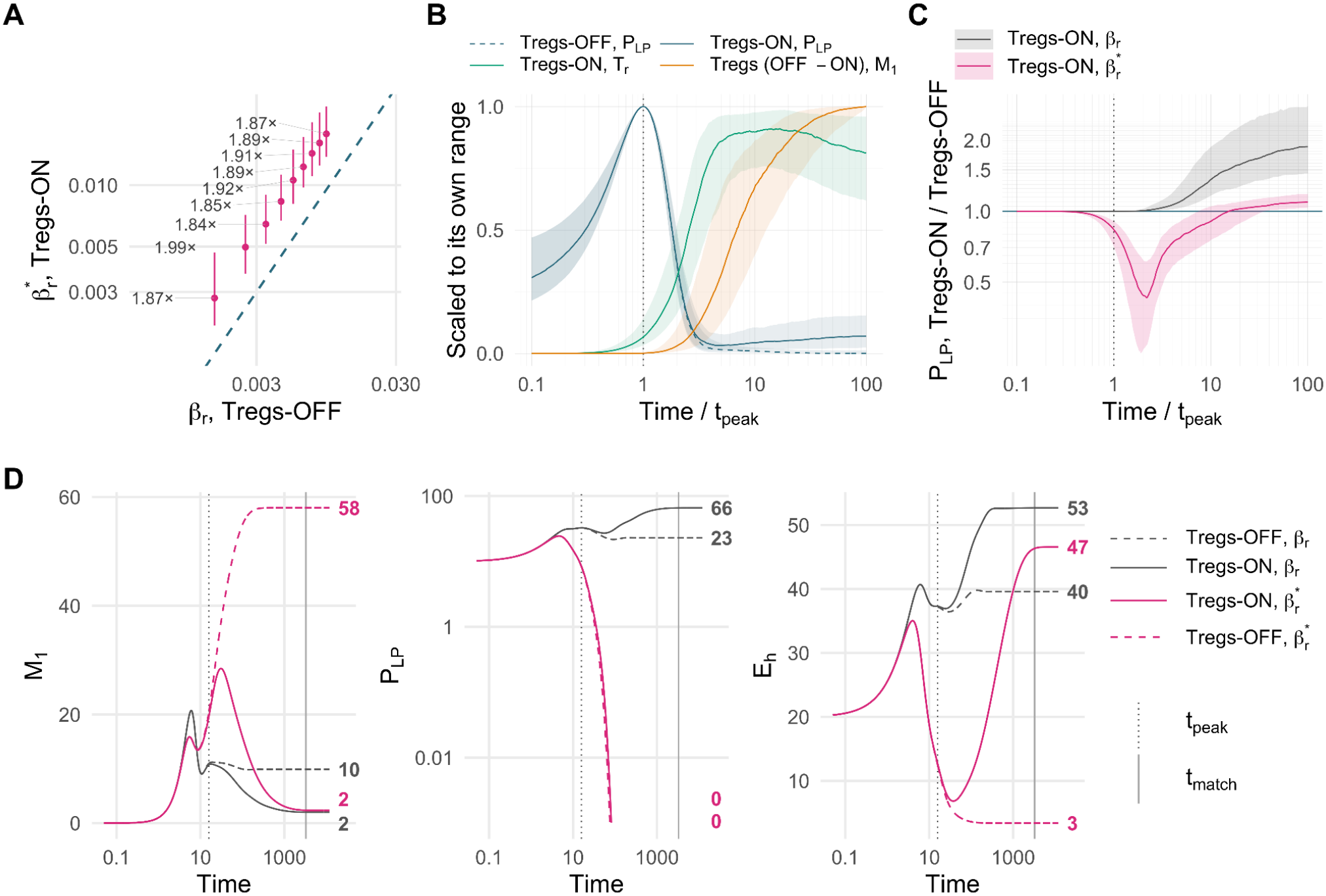
Tregs make innate immune aggression affordable. **(A-C)** Each simulation is run under three conditions: without Tregs (Tregs-OFF) at ROS production rate β_r_, with Tregs (Tregs-ON) at the same β_r_, and with Tregs at an adjusted rate β_r_^*^. The adjusted rate is chosen to match the cumulative epithelial damage of the Tregs-OFF system over a matching window [0, t_match_] (see Methods). **(A)** β_r_^*^ against β_r_ (log axes, the dashed line marks β_r_^*^=β_r_). Points show medians, bars indicate interquartile ranges, and labels give the median ratio β_r_^*^/β_r_. In **(B)** and **(C),** time is normalized by the time at which pathogen load first reaches a local maximum in the absence of Tregs, t_peak_ (dotted vertical line). **(B)** Lamina-propria pathogen load P_LP_ without Tregs (dashed) and with Tregs (solid), Treg level T_r_ (green), and Treg-mediated suppression of M_1_ (orange), each at the same β_r_ and scaled to their own range within each simulation. Lines represent medians and bands indicate interquartile ranges over 1,000 simulations drawn at random. **(C)** Pathogen load with Tregs relative to without Tregs (at β_r_) over time (log scale), with Tregs at β_r_ (gray) or at the damage-matched rate β_r_^*^ (magenta). Lines represent medians and bands indicate interquartile ranges over the same 1,000 simulations. As Treg-mediated suppression develops, the initial reduction in pathogen load diminishes (magenta). **(D)** Example time series showing pathogen clearance vs. persistence with and without Tregs, both simulated at β_r_=0.0075 and β_r_^*^=0.0279. Activated macrophages M_1_, pathogen load P_LP_, and healthy epithelium E_h_ are shown for all four arms. Color indicates the ROS production rate (gray β_r_, magenta β_r_^*^) and line type the presence of Tregs (dashed Tregs-OFF, solid Tregs-ON). The dotted vertical line marks t_peak_=16 and the solid gray line t_match_=3,257; numbers at the right give the final value of each arm. At β_r_^*^, Tregs enable pathogen clearance (t=162) at the same cumulative epithelial damage as Tregs-OFF at β_r_, while preserving a healthier epithelium at steady state (E_h_=47 vs. 40).

The benefit of this early pathogen reduction can be partly reversed once suppression develops (Fig. 4C). Although the cumulative pathogen load is lower with Tregs at β_r_* in 89.3% of simulations (median reduction of 6%), steady-state pathogen load is higher in 92.5% (Extended Data Fig. 5). However, this increase is small (median of 0.20 and 90th percentile of 1.0 units) relative to a carrying capacity of 100 units. In 10% of simulations, both cumulative and steady-state pathogen loads are higher with Tregs at β_r_* than without Tregs at β_r_ (Extended Data Fig. 5). This largely reflects the disproportionate weight that the matching window assigns to later stages when convergence times differ substantially. In these simulations, the system with Tregs takes a median of 8.3 times longer to converge, allowing a small difference in residual pathogen load (median of 0.9 units) to outweigh the early reduction. Indeed, restricting the window to the shorter convergence time yields a lower cumulative pathogen load with Tregs in 97.4% of these simulations (median reduction of 28%), leaving only 23 simulations (2.6%) with a higher cumulative pathogen load over this shorter window.

Most importantly, in 15 simulations the pathogen is cleared with Tregs at β_r_* but persists without them at β_r_ (Extended Data Fig. 5). The increase in innate aggression is greatest in these simulations (median β_r_*/β_r_ of 3.6, range 1.3–9.2). Without Tregs at β_r_*, the pathogen is also cleared in all 15 simulations, but at a median 1.6 times the cumulative epithelial damage and with final epithelial health a median of 43 units lower. Fig. 4D illustrates one such simulation across all four arms. At β_r_, the pathogen persists at 23% and 66% of carrying capacity without and with Tregs, respectively. At β_r_*, both systems clear the pathogen, but without Tregs, cumulative epithelial damage is 1.6 times as high and final epithelial health is substantially lower (E_h_=3 vs. 47). Regulation can therefore enable pathogen clearance not only by directly improving pathogen control but also by allowing the tissue to withstand stronger innate responses required to eliminate the pathogen.

### The key innovation of ancestral Tregs: antigen discrimination versus phenotypic stability

The analyses so far have assumed perfect discrimination between commensal and pathogenic antigens (η=1) and complete phenotypic stability under inflammatory conditions (φ=0) (Extended Data Table 1). These properties correspond to distinct evolutionary innovations. Antigen discrimination capacity (hereafter antigen specificity, η) is treated as a property of the ancestral Treg receptors, which could have been germline-encoded and selected to respond to conserved microbial signatures, or somatically diversified to a limited degree^50,88,103,104^, neither requiring clonal selection. Phenotypic stability reflects the regulatory program that maintains Treg identity, largely through epigenetic modifications at the Foxp3 locus that sustain its expression under inflammatory conditions^105–107^. We next ask how these properties contribute to the Treg benefit by relaxing each independently (η < 1, φ > 0), mimicking coarser antigen discrimination and limited or absent Foxp3-dependent regulation.

To test the effect of η and φ, we select simulations in which the system with baseline Tregs (η=1, φ=0) settles on the low-burden attractor and the system without Tregs on the high-burden one. These simulations span the full range of innate aggression (β_r_), pathogen growth rate (r_P_) and efferocytosis half-saturation load (K_g_) (see Methods). Each simulation is re-run across an 11×11 grid of phenotypic stability (1−φ) and antigen specificity (η) (Fig. 5), with 10 replicates per grid cell to account for stochasticity when η < 1 (see Methods). A run counts as rescued when the cell debris (E_a_+E_n_) settles below K_g_. We exclude a simulation if *i)* it is rescued in every grid cell or in none, *ii)* its probability of rescue (averaged over the other axis) varies by less than 0.5 along both axes, or *iii)* this probability fails to increase monotonically along at least one axis. The last criterion excludes regimes in which reducing phenotypic stability or antigen specificity paradoxically improves rescue, since randomly sampled rather than optimized Treg parameters (Extended Data Table 1) can lead to excessive suppression even in Treg-help cases. This leaves 440 of the original 930 simulations.

**Figure 5.**
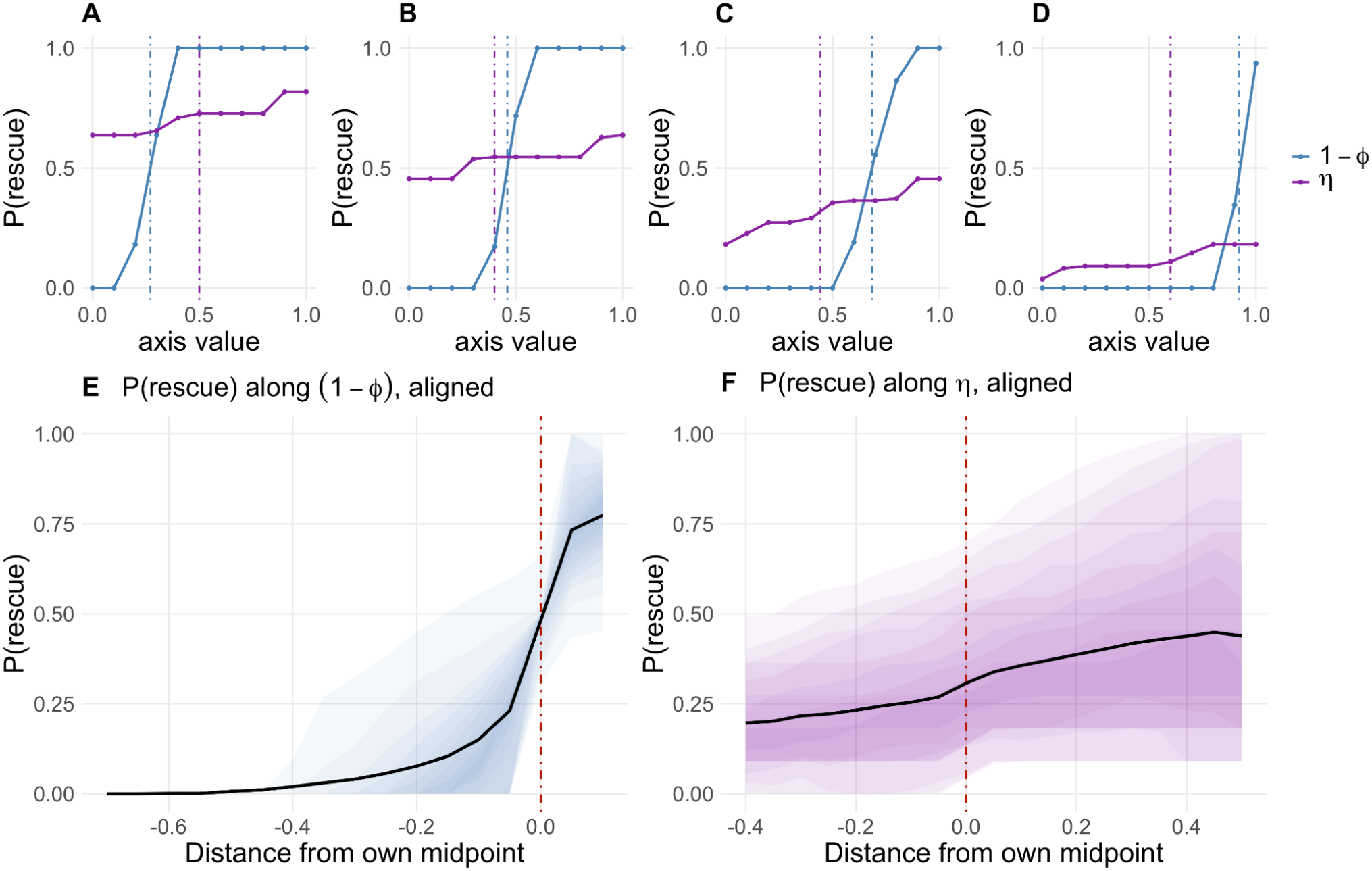
Stability and specificity change the probability of rescue in different ways. Each simulation is one parameter set at one level of initial epithelial health, for which the system is rescued with the baseline Treg (fully stable, φ=0, and fully specific, η=1) and is not rescued without Tregs. Simulations are performed on an 11×11 grid of Treg stability 1−φ and antigen specificity η, with 10 replicates per grid cell. A run counts as rescued when (E_a_+E_n_) < K_g_. After applying the exclusion criteria described in the main text, 440 simulations remain (177 sterile and 263 pathogenic; from 69 bistable and 371 monostable parameter sets with Tregs). **(A-D)** Four representative simulations illustrate variation in response midpoints across simulations. In each panel, the blue curve gives the probability of rescue (P(rescue)) as a function of phenotypic stability 1−φ, averaged over antigen specificity η, and the purple curve gives P(rescue) as a function of antigen specificity η, averaged over phenotypic stability 1−φ. Vertical dot-dashed lines mark each curve’s response midpoint. Each curve’s response midpoint is calculated as the parameter value at which P(rescue) first reaches halfway between that curve’s minimum and maximum, determined by linear interpolation between adjacent grid points. A midpoint is undefined where a curve is flat. The simulations are ordered by the midpoint of their stability response, which occurs at 0.27, 0.46, 0.68 and 0.92 in **(A)**, **(B)**, **(C)** and **(D)**, respectively. **(E-F)** The midpoint-aligned P(rescue) curves of all simulations along **(E)** phenotypic stability 1−φ and **(F)** antigen specificity η, averaged over the other axis. All 440 simulations have a defined midpoint for φ in **(E)** and 364 simulations have a defined midpoint for η in **(F)**. Curves are aligned by subtracting this midpoint from the parameter axis, placing it at zero (red dot-dashed line). Curves are only shown where at least 60% of them overlap for each value along their respective axes, with nine nested central quantile bands across simulations (5–95% to 45–55%, the fill darkening toward the median) and the mean over simulations (solid line in black).

Across the grid, phenotypic stability and antigen specificity contribute differently to the probability of rescue (P(rescue)). Averaged over specificity, P(rescue) rises from 0.04 at zero stability (φ=1) to 0.56 at 90% stability (φ=0.1), and to 0.92 in the final 10% alone (Extended Data Figs. 6A, 7A). Averaged over stability, P(rescue) rises from 0.15 to 0.40 in nearly equal steps, none exceeding 0.04 (Extended Data Fig. 6B). Across the entire grid, no single step along specificity increases P(rescue) by more than 0.07, whereas the final step along stability increases it by 0.29–0.42 (Extended Data Figs. 7A, 7B).

For each simulation, averaging over the other parameter yields two rescue-probability curves, one along phenotypic stability and one along antigen specificity. Because these curves reach the midpoint of their respective ranges at different values (Figs. 5A–D), averaging across unaligned curves blurs the shape of the individual transitions (Extended Data Fig. 6). Aligning each curve at its midpoint before averaging preserves the typical shape of the individual responses (Figs. 5E, 5F). Within one grid step around the midpoint, mean P(rescue) rises from 0.23 to 0.73 along stability but only from 0.27 to 0.34 along specificity (Figs. 5E, 5F). The same pattern holds for individual simulations: the largest single-step increase along stability has a median of 0.51, and in 17% of simulations, a single increment of 0.1 in 1−φ raises P(rescue) from 0 to 1. In contrast, no single-step increase along the specificity axis η exceeds 0.3, and in 89% of simulations, the largest increase is at most 0.1. Phenotypic stability therefore acts as a threshold that has to be crossed before Tregs prevent autoinflammation at all, while antigen specificity grades how reliably an already stable Treg population does so.

## Discussion

Existing hypotheses on Treg origins rely on features of extant vertebrate immunity, an approach that can lead to reciprocal evolutionary dependence^3^. We instead consider the need to prevent autoinflammation, a selective pressure that arises from innate immune dynamics alone, and hypothesize that the limited capacity of innate regulatory mechanisms to prevent it could have favored the emergence of ancestral Tregs. To investigate this hypothesis, we developed a mechanistic mathematical model of a putative ancestral immune system with germline-encoded or somatically diversified antigen recognition but without clonal selection, and explored whether a dedicated regulatory lineage could confer an additional fitness benefit.

We first examined the conditions under which the innate immune system’s own regulatory feedback, namely efferocytosis-driven macrophage deactivation^36,38^, can successfully resolve inflammation. The machinery underlying efferocytosis is conserved from nematodes to mammals^108,109^, and its coupling to inflammatory regulation is already present in invertebrates^110,111^. We deliberately provide this regulatory mechanism with the clearest possible signal by representing pathogen-induced damage as necrosis and macrophage-induced damage as apoptosis, even though this distinction is less clear in reality^94,95^. Under these conditions, efferocytosis-driven regulation enables recovery from initial injuries that would otherwise lead to an autoinflammatory state (Figs. 2A-E). However, a sufficiently severe initial injury overwhelms the capacity for clearance, blurring the distinction between pathogen- and macrophage-induced damage, and leaving the system in an autoinflammatory state. Moreover, even when efferocytosis-driven regulation successfully limits inflammation, the reduction in macrophage activation comes at the cost of pathogen control, leaving a higher residual pathogen load in most parameter sets (Figs. 2F, G). Thus, even under conditions designed to favor innate immune regulation, the system remains vulnerable to autoinflammation and faces an inherent trade-off between tissue protection and pathogen clearance.

We next introduced Treg-mediated regulation, which provides an additional route to macrophage deactivation that does not depend on epithelial debris, and therefore remains effective even when efferocytic clearance is overwhelmed. Our results show that Treg-mediated regulation promotes recovery in two distinct ways (Fig. 3, Extended Data Fig. 2). First, Tregs can lead to a healthier epithelium even when chronic inflammation persists (Fig. 3A, Extended Data Fig. 2A), and in some cases eliminate the chronically inflamed outcome altogether, allowing recovery regardless of the severity of the initial epithelial insult (Fig. 3B, Extended Data Fig. 2B). In the presence of pathogens, these improvements generally come at the cost of pathogen control, although the increase in residual pathogen load is small relative to the gain in epithelial health (Extended Data Figs. 1D, 1E). Second, Tregs can increase the severity of initial epithelial injury that the tissue can withstand, rescuing cases in which recovery would not be possible otherwise (Fig. 3A, Extended Data Fig. 2A). In the most extreme cases, Tregs increase the severity of tolerable initial injury by nearly half the total epithelial barrier under sterile conditions, and by a third in the presence of pathogens (Extended Data Figs. 1C, 1F). This benefit alone could have favored their initial selection by enabling recovery from injuries far more severe than innate regulatory mechanisms alone could resolve.

Tregs increase tolerance not only to initial epithelial injury but also to perturbations in epithelial debris, macrophage activation, ROS, danger signals, and pathogen load (see Supplementary Note *“Tregs provide lasting resilience against diverse forms of perturbation”*). Although we do not explicitly model therapeutic interventions, these findings suggest that recovery from chronic inflammation is possible by sufficiently reducing any one component of the inflammatory feedback loop without necessarily eliminating the original trigger.

The mechanism underlying these Treg-mediated benefits is the restoration of overwhelmed efferocytosis. Rather than directly promoting debris clearance or tissue repair, Tregs suppress macrophage inflammatory activity, reducing epithelial damage sufficiently for debris clearance to exceed its production (Fig. 3C). Thus, Tregs do not replace the innate system’s own regulatory machinery but restore its function when it would otherwise fail. This also explains why an additional layer of regulation can be advantageous even when innate immunity can resolve inflammation on its own. The two forms of regulation differ in both the sources and the complexity of the information they use. Efferocytosis-driven regulation responds only to the consequences of inflammatory damage. Treg-mediated regulation, on the other hand, requires not only that macrophages be active and present antigens, but also that those antigens be predominantly homeostatic. Tregs are therefore activated precisely when macrophages remain active, indicating ongoing inflammation, despite the antigenic environment suggesting that the pathogenic threat has declined—a situation in which an ongoing inflammatory response is no longer appropriate.

This precise timing of Treg-mediated suppression leaves the acute phase of infection largely unaffected. Only as the pathogen burden declines and homeostatic antigens become relatively more abundant does suppression become effective, by which point the innate response has already accomplished most of the pathogen clearance (Fig. 4B). This temporal separation generally allows Tregs to protect the epithelium at a relatively small cost to pathogen control, thereby enabling more aggressive innate responses without aggravating epithelial damage. At equal cumulative epithelial damage, the system with Tregs can sustain a median 1.9-fold higher rate of ROS production (Fig. 4A). This additional aggression strengthens early pathogen control, reducing cumulative pathogen burden in most simulations and, in some cases, enabling complete pathogen clearance where the infection would otherwise persist (Fig. 4D). Without Tregs, the same increase in aggression can also clear the pathogen, but at a substantially greater cost to the epithelium (Fig. 4D). Since innate aggression itself is a trait on which selection can act, ancestral Tregs, by reducing the epithelial cost of stronger innate responses, could have favored the subsequent evolution of greater innate effector potency. This is consistent with the view of innate and adaptive immune functions becoming evolutionarily interdependent, with each expanding the functional possibilities of the other^88,112^. Antigen specificity could therefore have been selectively advantageous not because it enabled a more specific effector response, but because it allowed a bystander response to be appropriately timed.

So far, we have assumed that ancestral Tregs can perfectly discriminate between commensal and pathogenic antigens and maintain their regulatory phenotype indefinitely under inflammatory conditions. In extant vertebrates, these capacities rest on distinct evolutionary innovations: somatic diversification and clonal selection, enabled by RAG domestication in jawed vertebrates and the independently evolved variable lymphocyte receptor (VLR) system in jawless vertebrates^88,112^; and the epigenetic maintenance of Foxp3 expression^105–107^. Although the emergence of Foxp3 precedes RAG domestication^87,113,114^, the relative timing of these events alone cannot establish when the hypothesized ancestral Tregs emerged. By independently relaxing the assumptions of perfect antigen discrimination and phenotypic stability, our model reveals a striking difference in their contributions to the selective advantage of ancestral Tregs. Increasing antigen specificity gradually improves the probability that Tregs rescue an otherwise autoinflammatory response: even rudimentary specificity, of the kind achievable with germline-encoded or minimally diversified receptors, confers a measurable advantage when averaged over the entire range of phenotypic stability (Fig. 5F, Extended Data Fig. 6B). In contrast, phenotypic stability exhibits threshold-like behavior, with Tregs rapidly losing their functional benefit as their regulatory phenotype becomes unstable (Fig. 5E). This asymmetry suggests that the critical evolutionary innovation in the emergence of a dedicated regulatory lineage was the establishment of a stable regulatory phenotype, rather than the acquisition of somatic diversification and clonal selection. This distinction has implications for the evolutionary timing of these events: if refined antigen discrimination was not required, ancestral Tregs could have evolved before RAG domestication, extending the plausible window for their emergence back to the period following the second whole-genome duplication on the gnathostome stem (Fig. 6), when Foxp3 had emerged but RAG-mediated receptor diversification had not yet been established.

**Figure 6.**
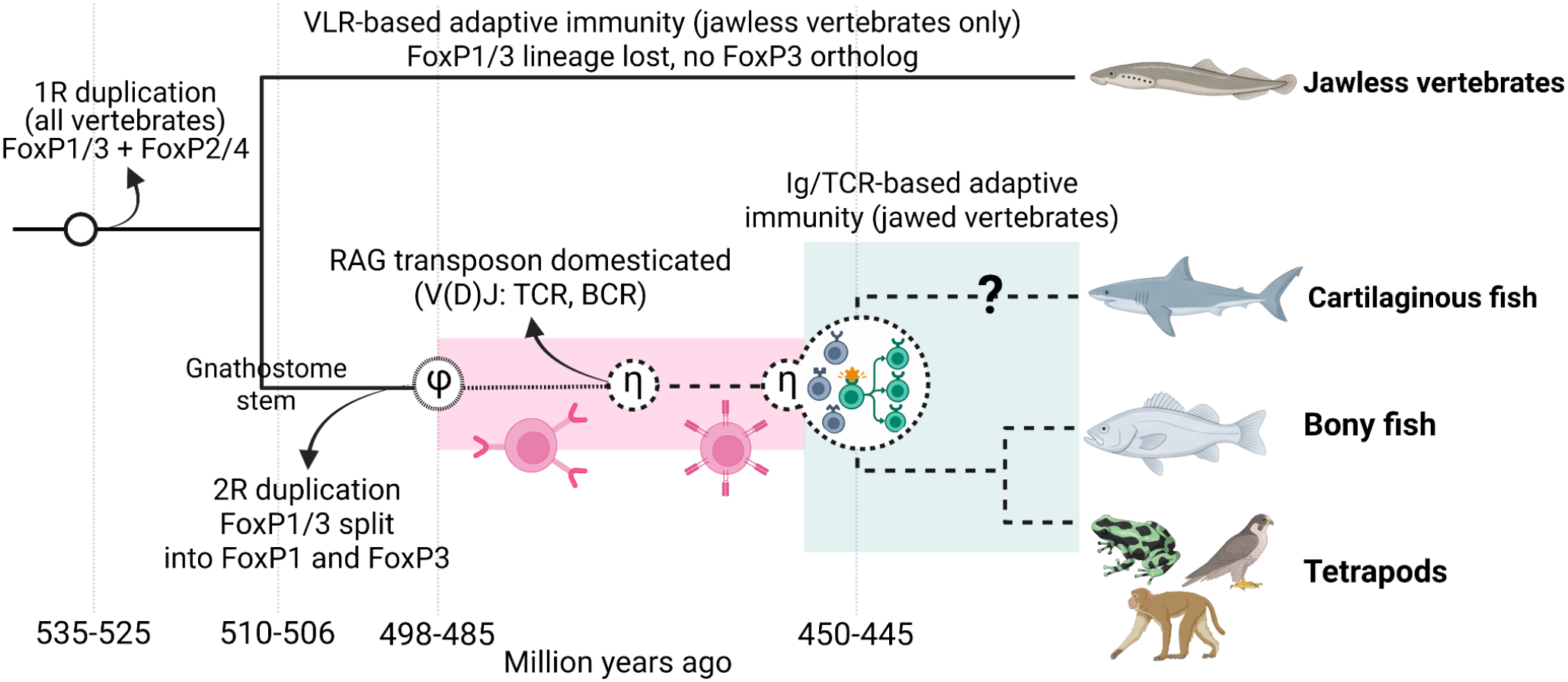
Proposed evolutionary window for the emergence of ancestral Tregs. Timing of the hypothesized ancestral Tregs relative to the founding events of jawed vertebrate adaptive immunity. The first whole-genome duplication (1R) preceded the divergence of jawless and jawed vertebrates and produced the ancestral FoxP1/3 and FoxP2/4 paralogs in all vertebrates; jawless vertebrates are likely to retain FoxP2/4 descendants and are likely to have lost the FoxP1/3 lineage, with no FoxP3 ortholog assigned so far^87^, and evolved a separate adaptive system built on somatically assembled variable lymphocyte receptors^88^. On the gnathostome stem the second duplication (2R) split FoxP1/3 into FoxP1 and FoxP3^87^, and the RAG transposon was subsequently domesticated (not independently dated), giving V(D)J recombination of T and B cell receptors^113,114^. The shaded pink band is the interval in which a Foxp3-dependent regulatory lineage could have emerged: it opens at 2R, which Foxp3 cannot predate, and closes before antigen-receptor-based clonal selection is running, which is before cartilaginous and bony fish diverged, since both retain it^23,115,116^. The two cells drawn within the band are the two forms ancestral Tregs could have taken: with germline-encoded antigen discrimination before RAG domestication and a somatically assembled receptor after it. The symbols φ and η mark the model parameters governing phenotypic instability and antigen discrimination, respectively, whose evolutionary implications are illustrated by the two possible forms of ancestral Tregs. Cartilaginous fish possess a FOXP3 ortholog^117^, but no regulatory cell population has been identified in this group (question mark in the figure), unlike in bony fish, where a Foxp3-dependent regulatory function has been demonstrated^118,119^ and a Treg-like population has been identified^120,121^. Divergence times and whole-genome duplication ages follow Yu *et al.*^122^, estimated from 177 genes with 33 fossil calibrations: 1R at 535.3–524.8 million years ago (Mya), the jawless/jawed divergence at 510.5–506.1 Mya, 2R at 498.4–485.2 Mya (an upper bound), and the cartilaginous/bony fish divergence at 450.1–445.1 Mya.

This asymmetry also yields a testable prediction: reducing phenotypic stability should produce a sharp loss of Treg benefit, whereas reducing antigen specificity should weaken it gradually. Potential experimental approaches to test these predictions are outlined in Supplementary Note *“Experimental strategies for testing the effects of phenotypic stability and antigen discrimination”*. The latter finding is particularly relevant in the gut, where commensal and pathogenic microbes share antigens recognized by the same TCRs^123,124^. A degree of ambiguity in antigen recognition is therefore inevitable regardless of how refined receptor specificity can become^125^, and our model offers a quantitative explanation as to why this ambiguity is not detrimental.

Importantly, the critical role of phenotypic stability also suggests that Treg evolution may have been variation-limited rather than selection-limited^3^. The selective pressure to prevent autoinflammation may have existed long before the second whole-genome duplication, given the ancient origins of inflammatory signaling pathways and the overlap between infection- and damage-induced signaling in invertebrates^126–128^. However, whether tissue damage alone can sustain inflammation in invertebrates remains unclear. The closest example comes from the *Drosophila* brain, where antimicrobial peptide expression remains at acute-infection levels for two weeks after pathogen clearance^129^. In other examples, either persistent inflammation depends on an ongoing microbial stimulus^130^, or a sterile insult is resolved by innate feedback alone^131^. Nevertheless, our hypothesis requires the selective pressure to prevent autoinflammation to predate the second whole-genome duplication, but not necessarily the emergence of vertebrates themselves. If the emergence of a stable regulatory lineage was variation-limited and its regulatory function was a prerequisite for the subsequent expansion of antigen receptor diversity, this evolutionary sequence could help explain why highly diversified, RAG-based adaptive immunity emerged only in jawed vertebrates (Fig. 6), despite the much older selective pressure to prevent autoinflammation. Although the VLR system generates considerable receptor diversity, jawless vertebrates may have a weaker need for regulation, as VLR specificities arise through combinatorial assembly of germline-encoded cassettes and are therefore largely predictable^88^. Additionally, jawless vertebrates may rely more heavily on central tolerance, since lamprey thymoids contain cells that ectopically express peripheral tissue antigens^132^. Whether jawless vertebrates possess regulatory lymphocytes or depend on alternative peripheral tolerance mechanisms remains unknown^133^.

The apparent absence of a Foxp3-expressing regulatory population in cartilaginous fishes presents a challenge for our hypothesis (Fig. 6), although whether this reflects a true absence remains disputed. Based on the elephant shark genome, Venkatesh *et al.* concluded that Tregs are absent or atypical in cartilaginous fishes^134,135^, a conclusion disputed by Dijkstra^136^. Cartilaginous fishes possess orthologs of all four FOXP family members, and the sequence of their FOXP3 DNA-binding domain is not atypical among non-mammalian vertebrates^117^. What remains missing is therefore the cell rather than the gene. Two single-cell surveys of shark lymphoid tissues identified multiple T cell subsets but no regulatory population^137,138^; however, neither survey included Foxp3 among its markers nor sampled the thymus or mucosal tissues. Determining whether a Foxp3-dependent regulatory lineage exists in cartilaginous fishes is a direct test of the timing proposed in Fig. 6.

Several limitations of the model should be acknowledged. The system is intentionally minimal, omitting known features of mucosal immunity such as alternative macrophage phenotypes, dynamic macrophage polarization, and colonization resistance, and simplifying several interactions through mass-action kinetics. Additionally, the parameter space is not directly constrained by empirical data, a limitation difficult to avoid when modeling an evolutionary scenario from roughly 500 million years ago. We therefore explore a broad parameter space to identify general principles, focusing on the range of possible outcomes rather than interpreting their frequencies as estimates of their likelihood of occurrence. This broad exploration also revealed conditions under which Tregs worsen infection outcomes, which we discuss in detail in the Supplementary Note *“When Tregs are harmful”*. Our model should thus be regarded as a proof of principle, demonstrating the sufficiency of the proposed regulatory mechanism under these simplified assumptions.

How ancestral Tregs acquired the ability to associate homeostatic antigens with suppressive function remains an open question that lies outside the scope of our model. Selection across generations could have favored regulatory cells that respond preferentially to homeostatic antigens, while exposure to commensal antigens under non-inflammatory conditions during early development could have established or reinforced this association. These mechanisms are not mutually exclusive, and neither requires refined antigen discrimination. As our model shows (Fig. 5F), germline-encoded or minimally diversified receptors could have provided sufficient discrimination to confer a selective advantage, with somatically diversified receptors subsequently adding antigenic resolution to this existing mechanism rather than replacing it. Consistent with this possibility, homeostatic cues independent of antigen receptor specificity still contribute to Treg generation in mice, where commensal-derived butyrate acts directly on T cells to promote extrathymic Treg differentiation^11^.

Despite these limitations, our model offers a new perspective on the evolutionary origins of peripheral tolerance and adaptive immunity. The need to prevent autoinflammation could have favored the emergence of a dedicated regulatory lineage before the need to control self-reactive lymphocytes arose. Once established, this lineage could have altered the evolutionary trajectory of both innate and adaptive immunity by enabling more potent innate effector responses and facilitating the subsequent expansion of antigen receptor diversity. If the emergence of ancestral Tregs was variation-limited rather than selection-limited, the proposed evolutionary sequence (Fig. 6) could help explain why highly diversified, RAG-based adaptive immunity emerged specifically in jawed vertebrates, while offering a resolution to the problem of reciprocal evolutionary dependence between dominant tolerance and Darwinian immunity.

## Methods

### Mathematical Model

Our mathematical model describes a mucosal immune system in which epithelial injury allows luminal microbes to enter the lamina propria, triggering innate immune responses that can cause further epithelial damage and sustain inflammation. The model consists of 13 ordinary differential equations (Eqns. 2.1–2.13) describing the dynamics within and between two compartments, the gut lumen (L) and the lamina propria (LP), separated by the epithelium. Model parameters are listed in Extended Data Table 1. A biologically interpretable illustration of the model is presented in Fig. 1 and a compartmental diagram in Extended Data Fig. 8, with each term of the ordinary differential equation system explained in Extended Data Table 2.

The state variables include luminal pathogens (P_L_); LP pathogens (P_LP_) and commensals (C_LP_); healthy (E_h_) and apoptotic (E_a_) epithelial cells; necrotic epithelial debris (E_n_); resting (M_0_) and activated (M_1_) macrophages; reactive oxygen species (R); resting (T_0_) and activated (T_r_) regulatory T cells (Tregs); danger signals (D); and suppressive signals (S). Luminal commensals (C_L_) are maintained as a fixed reservoir rather than a dynamic state variable. Total macrophage and Treg populations are conserved, such that M_0_+M_1_=K_M_ and T_0_+T_r_=K_T_ throughout each simulation.

#### Epithelial dynamics

Epithelial injury serves as the initial perturbation, implemented as a deficit of healthy epithelium replaced by an equal amount of necrotic debris, allowing luminal microbes to translocate into the LP. Healthy epithelial cells are damaged through two mechanisms: collateral damage caused by ROS, which produces apoptotic cells, and direct injury by LP pathogens from the basolateral side, which produces necrotic debris (Eqns. 2.1-2.3). Apoptotic cells undergo secondary necrosis unless cleared by macrophages (Eqn. 2.2). Both apoptotic cells and necrotic debris are removed through macrophage phagocytosis (Eqns. 2.2, 2.3), whose efficiency declines with increasing debris load (see section ***Innate regulation and resolution***). Epithelium is replenished at a rate proportional to the epithelial injury (K_E_−E_h_) (Eqn. 2.1), where K_E_ denotes the maximum level of epithelial health, representing a fully intact epithelium.

#### Microbial dynamics

We assume that microbial translocation has a negligible effect on the luminal microbial reservoir, so translocation does not deplete the luminal pools (Eqns. 2.4-2.6). Pathogens grow logistically in the lumen, with carrying capacity K_L,P_ (Eqn. 2.4), while luminal commensals C_L_ are maintained as a fixed reservoir. Both pathogens and commensals translocate into the LP at rates proportional to the fraction of injured epithelium (1 − E_h_/K_E_), with the rate of translocation decreasing as their respective LP populations approach their carrying capacities in the LP (Eqns. 2.5, 2.6). Within the LP, pathogens grow logistically with carrying capacity K_LP,P_, whereas commensals do not replicate (Eqn. 2.5). Pathogens are assumed to grow at the same rate r_P_ both in the lumen and in the LP (Eqns. 2.4, 2.5). Both microbial populations are cleared by resting and activated macrophages through engulfment and by ROS produced by activated macrophages (Eqns. 2.5, 2.6). These clearance mechanisms do not distinguish between commensals and pathogens. Luminal pathogens are additionally controlled by antimicrobial peptides (AMPs), whose secretion is induced by microbial and inflammatory signaling^139^. Therefore, in our model, we assume that this secretion is proportional to the danger signals (Eqn. 2.4).

#### Pro-inflammatory signaling

Microbes in the LP release microbe-associated molecular patterns (MAMPs), while necrotic epithelial debris releases damage-associated molecular patterns (DAMPs). These two sources contribute to a cumulative danger signal compartment D, with their relative contributions determined by the parameter *w* (Eqn. 2.7). Danger signals activate resting macrophages at rate τ_01_D (Eqns. 2.8, 2.9). Activated macrophages produce ROS at rate β_r_ (Eqn. 2.11), which contributes to microbial clearance (Eqns. 2.5, 2.6) but also causes collateral epithelial damage (Eqn. 2.1). Therefore, the parameter β_r_ represents the “aggressiveness” of the innate immune response. Epithelial injury and macrophage activation can thus reinforce one another through a positive inflammatory feedback loop.

#### Innate regulation and resolution

The model incorporates several mechanisms that limit inflammation and promote epithelial recovery. Danger signals and ROS decay at rates τ_D_ and μ_R_, respectively (Eqns. 2.7, 2.11). Activated macrophages also spontaneously return to their resting state at rate τ_1,d_ (Eqn. 2.9). In addition, macrophages clear apoptotic cells and necrotic debris through phagocytosis, with the engulfment of apoptotic cells (efferocytosis) inducing the deactivation of activated macrophages (Eqns. 2.8, 2.9). The efficiency of debris clearance is represented by a decreasing Hill function g[E_a_+E_n_] (Eqn. 1.1), which approaches its maximum rate of ε at low debris loads and declines toward a minimum ε_0_ as the total debris load increases. The parameter K_g_ denotes the debris load at which clearance efficiency is halfway between these limits. When debris accumulates beyond this level, i.e., E_a_+E_n_>>K_g_, efferocytosis becomes overwhelmed, weakening both debris removal and efferocytosis-driven macrophage deactivation.

#### Treg-mediated regulation

Tregs transition between resting and activated states (Eqns. 2.12, 2.13). Their activation depends on macrophage activation and the relative abundance of commensal and pathogenic signatures in the LP, represented by the commensal fraction C_rat_ (Eqn. 1.4). Activated Tregs produce suppressive signals (Eqn. 2.10) that drive inflammatory macrophages back to their resting state (Eqns. 2.8, 2.9) independently of efferocytosis-driven regulation. Activated Tregs also spontaneously return to their resting state at rate τ_t,d_ (Eqns. 2.12, 2.13). In the baseline model (φ=0, η=1), Tregs perfectly discriminate between commensal and pathogenic antigens and maintain their regulatory phenotype independently of inflammation. We subsequently relax these assumptions by introducing imperfect antigen discrimination (η<1) (Eqn. 1.5) and inflammation-dependent phenotypic instability (φ>0) (Eqn. 1.6), allowing us to vary the two properties independently (Fig. 5). With φ∈(0,1], the deactivation rate of activated Tregs increases with the danger signal D relative to its largest attainable steady level σD/τD (Eqn. 1.6). φ=0 recovers the baseline Treg, and the modification is deterministic. With η∈[0,1), Tregs read the true commensal fraction with probability η and a value drawn uniformly at random (thus unrelated to the tissue state) with probability 1−η during the time interval *t ∈* [ *k , k* + 1 ) (time is divided into unit intervals [k,k+ 1), k=0,1,…) (Eqn. 1.5). η=1 recovers the baseline Treg, and at η=0 Treg activation is driven entirely by the uniform draws. Simulations with η<1 used a maximum internal step of one time unit, matching the interval on which the perceived commensal fraction is held constant, and the system was realized 10 times to account for the stochasticity. Their states were summarized as means over the second half of the run since such a trajectory is perturbed continually and does not settle on a fixed point.

#### Auxiliary quantities

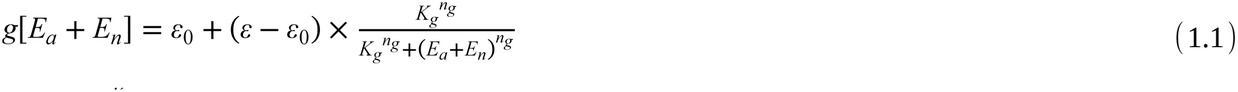

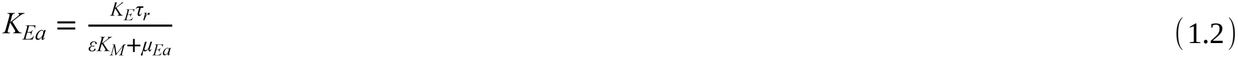

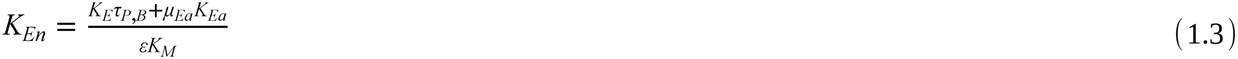

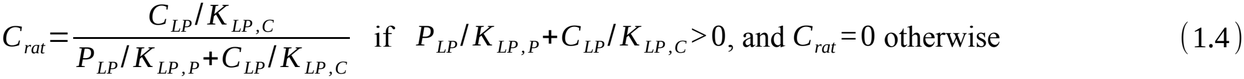

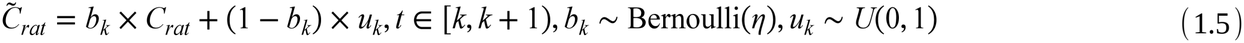

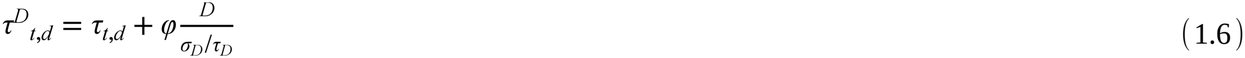

#### Differential Equation System

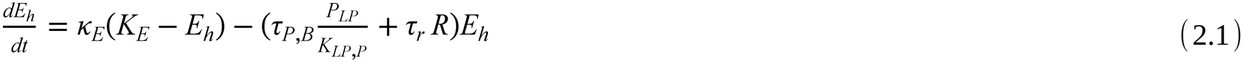

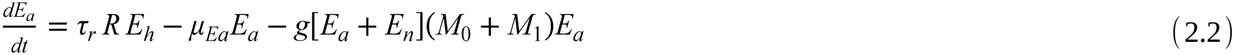

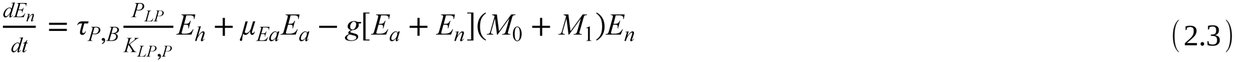

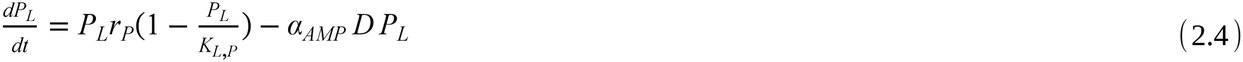

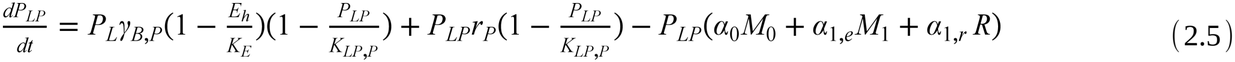

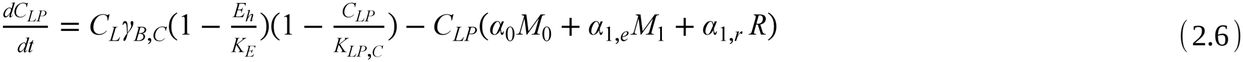

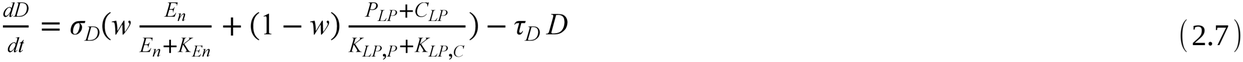

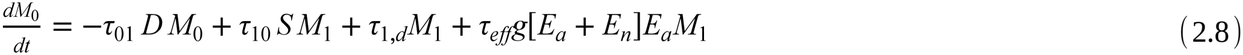

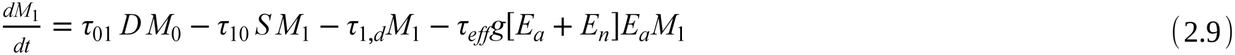

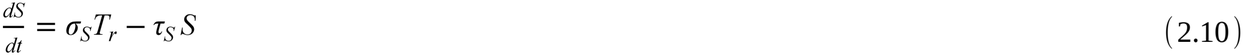

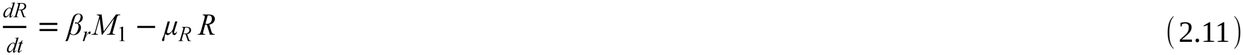

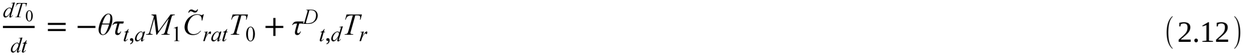

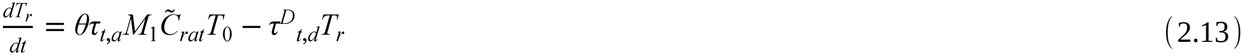

### Parameter sampling

The 22 kinetic parameters (all except φ and η; Extended Data Table 1) were drawn jointly by Latin hypercube sampling (LHS). For each parameter, the unit interval was divided into equal strata, one uniform draw was taken in each stratum, and the strata were permuted independently for every parameter, so that the sample covers every parameter range evenly. No correlation between parameters is imposed. Each rate was then mapped log-uniformly onto its range in Extended Data Table 1; the weight *w* was mapped linearly. In total 6,000 kinetic parameter vectors of length 22 were generated.

### Simulations

Every kinetic parameter vector was integrated along the full grid of K_g_×β_r_×r_P_×E_h_(0)×θ (Extended Data Table 1; 7×9×7×11×2=9,702 simulations per vector). A kinetic parameter vector together with one value of K_g_, β_r_ and r_P_ is referred to as a parameter set; it is the unit of all counts below.

The initial state is an epithelium with E_h_(0) healthy cells, with the missing cells present as necrotic debris, E_n_(0)=K_E_−E_h_(0). All macrophages and Tregs start in a resting state (M_0_=K_M_, T_0_=K_T_) and all other states are zero, except that on the pathogenic branch the lumen additionally carries P_L_(0)=500 and the lamina propria P_LP_(0)=10. E_h_(0)=100 was excluded since with no debris and no lamina-propria microbes, the intact epithelium is an unstable fixed point of the sterile system that would not move toward any basin.

The ODE system given in Eqns. 2.1–2.13 was integrated with the lsodar solver of the R package deSolve (absolute tolerance 10^−14^, relative tolerance 10^−8^, maximal internal step 5) to T=12,000 time units. Near a stable fixed point, small deviations decay approximately exponentially, with the slowest rate set by the eigenvalue of the Jacobian whose real part is closest to zero. Among the stable fixed points found in a preliminary batch, the slowest decay rate was approximately 5×10^−4^, so that by T=12,000 such a deviation would have decreased to about 0.25% of its initial value, below the 1% tolerance of the convergence check applied to every parameter set after the attractors were identified (see below). To prevent biologically implausible dynamics at negative state values, derivatives are evaluated at max(x, 0) for each state variable x. A root-finding event sets both pathogen compartments (lumen and lamina propria) to exactly zero once both have fallen below 10^−11^, to prevent a population driven to arbitrarily small values from regrowing once macrophages are suppressed. An integration is considered failed if the solver raises an error or warning, or fails to reach T. Across the 6,000 kinetic parameter vectors and the 441 combinations of K_g_, β_r_ and r_P_, 2,646,000 parameter sets were scheduled, of which 2,642,031 returned a result under both Treg conditions; the remaining 3,969 were lost to integration failure.

### Attractor Assignment

#### Fixed points and stability

For each parameter set and both Treg conditions (*θ*=0 for Tregs-OFF and *θ*=1 for Tregs-ON), we identified the system’s fixed points and determined their stability. In the sterile branch, every state variable at a fixed point can be written in closed form as a function of the total epithelial debris E_a_+E_n_, reducing the fixed-point problem to a single nonlinear equation in E_a_+E_n_. Its roots were found numerically by evaluating the equation on a dense grid over a bounded interval and solving each sign change with a one-dimensional root finder. In the pathogenic branch, the fixed-point conditions reduce to three nonlinear equations in (M_1_, P_LP_, E_a_+E_n_), which were solved by Newton’s method with a backtracking line search (damped Newton^140^). Because Newton’s method converges to a single root from each initial guess, we used 120 starting points distributed across the ranges of M _1_, P_LP_ and E_a_+E_n_. We additionally used the final states at t=T of the 11 simulations along the E_h_(0) axis as starting guesses. Since a converged simulation ends on its attractor, starting Newton’s method from these final states helps ensure that every attractor reached from the sampled initial conditions is identified.

After identifying the fixed points, we assessed their stability using the eigenvalues of the Jacobian matrix. A fixed point was classified as stable if all eigenvalues had negative real parts. Because the conservation laws M_0_+M_1_=K_M_ and T_0_+T_r_=K_T_ introduce two zero eigenvalues into the full Jacobian, M_0_ and T_0_ were eliminated before calculating the eigenvalues. In borderline cases in the pathogenic branch, where the largest real part was numerically close to zero, stability was assessed by slightly perturbing the fixed point and integrating the system forward. The fixed point was classified as stable if the perturbation did not grow significantly (by at most a factor of five over 20,000 time units). Only stable fixed points were retained as attractors.

#### Attractor assignment

Having identified the attractors, we next determined which one was reached from each of the 11 initial epithelial health levels, thereby identifying the basins of attraction along the Eh(0) axis. Each trajectory’s final state was assigned to the nearest fixed point, and the assignment was then verified by checking that the final state had indeed converged to that fixed point (see section ***Convergence check***).

The nearest fixed point was determined using a scaled squared distance calculated as the sum of (( *x* ( *T* )- *x* *)/(∣*x* *∣+ 1 ))^2^ across all state variables, where *x* ( *T* ) is the final value and *x* * the fixed-point value of each state variable. This scaling accounts for differences in magnitude between state variables. Trajectories whose nearest fixed point was a saddle, or for which no fixed point was identified, were left unassigned. Fixed points differing by less than one unit in both epithelial health (E_h_) and lamina-propria pathogen load (P_LP_) were treated as the same attractor. Attractors were ranked by their total burden, 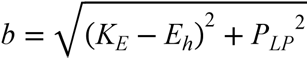, which gives equal weight to one unit of epithelial injury and one unit of pathogen load. In the sterile branch, this measure reduces to the epithelial injury only. The lowest-burden attractor reached from the sampled initial conditions was designated the low-burden attractor, whose basin is characterized below.

The basins of attraction along the Eh(0) axis were determined from the attractor assignments of the initial conditions. When the outcome switched exactly once between the low-burden attractor and any other attractor along the axis, the threshold Eh(0)* separating the two basins was located by bisection between the bracketing initial conditions. At each iteration, the midpoint was simulated and assigned to an attractor using the procedure described above, until the bracket was at most 0.1 units wide. The threshold was then defined as the midpoint of the final bracket. Its direction was classified as increasing when initial conditions above the threshold reached the low-burden attractor, indicating that higher initial epithelial health favored recovery; only parameter sets with an increasing threshold under Tregs-OFF enter the analyses below (see section ***The bistability gate***). No threshold was reported when (1) all assigned initial conditions reached the same attractor, (2) the outcome switched more than once along the axis, or (3) a bisection midpoint could not be assigned to a stable fixed point.

#### Convergence check

Because the horizon T was calculated in advance from the eigenvalues of a sample of fixed points, convergence was verified for every parameter set. For each trajectory assigned to a stable fixed point, the deviation of its final state from that fixed point was computed for each of the 13 state variables as ∣*x* ( *T* )- *x* *∣/ (∣*x* *∣+ 1 ), where *x* ( *T* ) is the value of the state at the end of the integration and *x* * is the value at the fixed point. The largest deviation across the 13 variables was used as the convergence error for that trajectory. A parameter set was retained only if the median convergence error across its 11 initial conditions was at most 10^−2^ in both the Tregs-OFF and Tregs-ON systems. This criterion excluded 17,769 of the 2,642,031 parameter sets (0.67%), leaving 2,624,262 parameter sets: 375,416 sterile and 2,248,846 pathogenic.

### Efferocytosis-driven regulation analysis

Fig. 2 rests on a separate experiment in which a knockout arm is integrated alongside the intact model. To isolate the regulatory feedback mediated by efferocytosis, we set τ_eff_=0 in the knockout arm while leaving the debris-clearance function g[E_a_+E_n_] unchanged. Thus, debris clearance remains intact, but efferocytosis-driven macrophage regulation is disabled. Because clearance remains load-dependent, the knockout arm was simulated at every value of K_g_.

The experiment comprised 10,500 sampled parameter combinations without K_g_, each with one value of β_r_ and one of r_P_ (1,500 sterile and 9,000 pathogenic). Each combination was then evaluated under both model configurations at all seven values of K_g_, across 21 equally spaced initial epithelial-health values, E_h_(0) ∈ [0, 99]. This yielded 73,500 intact and 73,500 knockout parameter sets, comprising 10,500 sterile and 63,000 pathogenic sets in each arm. The example system shown in Figs. 2A and 2B was re-integrated over a finer set of initial conditions: eight values of epithelial health for the phase portrait (Eh(0)={2, 16, 30, 44, 58, 72, 86, 97}) (Fig. 2A) and 80 equally spaced values over Eh(0) ∈ [1, 99] for the basin map (Fig. 2B), each integrated to t=4,000.

To ensure equal representation of parameter levels in Figs. 2F and 2G, each of the 54 (β_r_, r_P_) combinations was subsampled to a common size K, set to the smallest cell available (K=19), and the median ΔP_LP_ was taken over the pooled subsample. Each plotted point is the median of 1,000 such subsamples drawn without replacement; the shaded band is the 2.5–97.5% range of the medians of 400 subsamples drawn with replacement.

### The bistability gate

To study how Tregs change the behavior of the system, we restricted the analysis to parameter sets in which innate mechanisms alone can already resolve a subset of initial injuries but not others. A lineage that cannot resolve any injury through innate mechanisms alone would be unlikely to survive long enough to evolve an additional layer of regulation, whereas one that resolves every injury would not face sufficient selective pressure to do so (both monostable without Tregs). Therefore, parameter sets were filtered using four criteria based on the Tregs-OFF system alone: *i)* the system is bistable, i.e., two attractors are reached from the E_h_(0) axis; *ii)* these attractors differ clearly in outcome, with total burdens more than 20 units apart (the total burden ranges from 0 to 100√2 ≈ 141); *iii)* the outcome switches exactly once along the E_h_(0) axis, so that a single threshold E_h_(0)* exists; and *iv)* the low-burden attractor is reached from larger E_h_(0) levels (E_h_(0) > E_h_(0)*) and the high-burden attractor from lower ones. Note that the same 20-unit burden separation criterion was used to identify bistability in the efferocytosis-driven regulation analysis (Fig. 2).

The opposite arrangement, in which greater initial injury leads to the low-burden attractor, occurs only in the pathogenic branch and becomes more frequent as pathogen growth rate r_P_ increases. Importantly, in these parameter sets, neither attractor represents a resolved state. The attractor reached from more severe injuries is characterized by overwhelmed efferocytosis, with a median debris load (E_a_+E_n_) of 238 versus 11.8 at the alternative attractor, and the clearance function g[E_a_+E_n_] effectively at its minimum in 97% of parameter sets. The alternative attractor, however, carries a higher pathogen load (median PLP of 68.6 versus 22.2). Because total burden accounts for epithelial health and pathogen load but not accumulated debris, the overwhelmed state is nevertheless classified as the low-burden attractor. In contrast, the low-burden attractor in the retained pathogenic parameter sets (that follow the four criteria described above) represents a resolved state, with functional efferocytosis, a median debris load of 9.5 and a median PLP of 4.0. We therefore excluded the reversed configuration because the low-burden attractor does not represent the same biological outcome in the two arrangements.

Applying these four criteria to the 2,624,262 parameter sets retained after the convergence check left 146,825 parameter sets (89,328 sterile and 57,497 pathogenic), drawn from 3,139 of the 6,000 sampled kinetic parameter vectors. We refer to these as the “gated set”.

### The effect of Tregs

Within the gated set, the effect of Tregs was judged on the low-burden attractor alone, by comparing its total burden 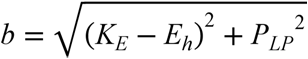 with and without Tregs, namely Δb_low_=b_low_(Tregs-ON)−b_low_(Tregs-OFF). A parameter set was labeled Treg-help if Δb_low_<−1, Treg-harm if Δb_low_>1, and Treg-neutral if the burden changed by less than one unit in either direction. Treg-harm did not occur in any sterile parameter set. The gated set contains 43,375 sterile Treg-help, 45,953 sterile Treg-neutral, 17,495 pathogenic Treg-help, 34,756 pathogenic Treg-neutral and 5,246 pathogenic Treg-harm parameter sets.

#### Bistability with Tregs

Each gated parameter set was additionally recorded as either remaining bistable with Tregs, i.e., reaching two or more attractors along the E_h_(0) axis under Tregs-ON, or becoming monostable, i.e., reaching only the low-burden attractor from every initial condition under Tregs-ON, so that recovery no longer depends on the initial injury. We did not observe a single Tregs-ON attractor closer to the high-burden than the low-burden attractor of the Tregs-OFF system. Of the 146,825 gated parameter sets, 132,953 remain bistable (78,169 sterile and 54,784 pathogenic) and 13,872 become monostable (11,159 sterile and 2,713 pathogenic).

Note that becoming monostable under Tregs-ON is a statement about the sampled initial conditions (E_h_(0) axis) rather than about the system as a whole. The fixed-point search described above recovered a second stable Tregs-ON fixed point away from the E_h_(0) axis in 763 of the 11,159 sterile, 581 of the 1,270 pathogenic Treg-help and 554 of the 1,180 pathogenic Treg-harm monostable parameter sets. These fixed points exist and are stable, but no trajectory starting on the E_h_(0) axis reaches them. The remaining 263 pathogenic monostable parameter sets are Treg-neutral and were not examined.

#### Branches

Throughout, we distinguish two settings: the sterile branch, the 89,328 gated parameter sets without pathogen growth (r_P_=0), and the pathogenic branch, the 57,497 with pathogen growth (r_P_>0). In the sterile branch Tregs are either helpful or neutral; Treg-harm does not occur, because without a pathogen there is no pathogen control to be traded against epithelial health. In the pathogenic branch all three effects occur. Unless stated otherwise, the analyses that follow use the Treg-help parameter sets of each branch, together with the pathogenic Treg-harm parameter sets where the two are contrasted. Treg-neutral parameter sets are not analyzed, since Tregs move the burden of the recovered state by less than one unit there, leaving no benefit or cost to characterize.

### The rescue gap

The rescue gap is the distance the threshold E_h_(0)* moves when Tregs are included in the system, formulated as ΔEh(0)*=Eh(0)*_OFF_−Eh(0)*_ON_. A positive gap means that Tregs widen the range of initial injuries from which the tissue reaches the low-burden attractor, so that recovery begins from a more damaged epithelium than it does without Tregs.

A rescue gap can be computed as a difference between thresholds only when both Eh(0)*_OFF_ and Eh(0)*_ON_ exist and both systems switch from the low-burden to the high-burden attractor (but not the reverse) as the initial level of epithelial injury increases. We therefore excluded 2,443 pathogenic Treg-help and 2,313 Treg-harm parameter sets in which the Tregs-ON system followed the reverse relationship between the assigned attractors and the level of initial epithelial injury (see criterion *iv)* above). No such cases occurred in the sterile branch. An additional 6 sterile, 57 pathogenic Treg-help and 11 Treg-harm parameter sets were excluded because their Tregs-ON outcomes could not be assigned. This left 89,322 sterile, 14,995 pathogenic Treg-help and 2,922 Treg-harm parameter sets for further analysis.

When Tregs make the system monostable, the low-burden attractor is reached from every initial condition, leaving no Tregs-ON threshold. We therefore record the full extension of the resolving range, Eh(0)*_OFF_−0, as a censored rescue gap, representing a lower bound on the true shift. This applies to 11,159 sterile, 1,270 pathogenic Treg-help and 1,180 pathogenic Treg-harm parameter sets.

Both thresholds are located by bisection to a bracket of at most 0.1 units, meaning a gap is resolved only to that scale. Every measured gap is a multiple of 0.078125, the step reached after seven halvings of a bracket of width 10. A gap of zero therefore means that Tregs moved the threshold by less than one step.

### Matching cumulative epithelial damage

To compare innate immune aggression at equal tissue damage (Fig. 4), we restricted the analysis to pathogenic simulations in which pathogens persisted without Tregs (Tregs-OFF) and cumulative epithelial damage was at least 5% lower with Tregs (Tregs-ON) at the same ROS production rate β_r_, leaving 8,789 simulations. Convergence time was defined as the point after which all state variables remained within 1% of their final values, or within 0.01 units for variables approaching zero. For each simulation, the matching window extended to the longer convergence time of the Tregs-ON and Tregs-OFF systems. We then increased β_r_ in the Tregs-ON system until its cumulative epithelial damage matched that of the Tregs-OFF system, defining the adjusted rate at β_r_*, recalculating the matching window at each iteration.

## Data and code availability

All code required to reproduce the model, simulations, data processing, and figures is available at https://github.com/burcutepekule/ancestral_tregs and archived at https://doi.org/10.5281/zenodo.24202659. The repository includes the ODE system, parameter sampling and simulation pipelines, fixed-point calculations, filtering procedures, and a script for each figure. It also provides the underlying figure data as CSV files, including the sampled parameter vectors, the retained parameter sets with their fixed points, and the results of each individual experiment. The complete simulation output, covering 2,642,031 parameter sets, is too large for the repository; it can be regenerated from the provided parameter vectors with the sweep pipeline in the repository or obtained from the corresponding author on request.

1 Throughout the manuscript, we use basin boundary and separatrix interchangeably. The distinction matters for systems with fractal basin boundaries, which arise in chaotic systems; however, in our system, every trajectory we integrate comes to rest at a fixed point.

