## Extended Data for "Ancestral Tregs may have evolved before adaptive immunity in jawed vertebrates: a modeling study"

*Corresponding author. Email: burcu.tepekule@unibas.ch
[a] BT and LM contributed to this work equally
[b] VM, RDK, and CJEM contributed to this work equally


**The file includes (in order):**

Extended Data Figures 1-8
Extended Data Tables 1-2

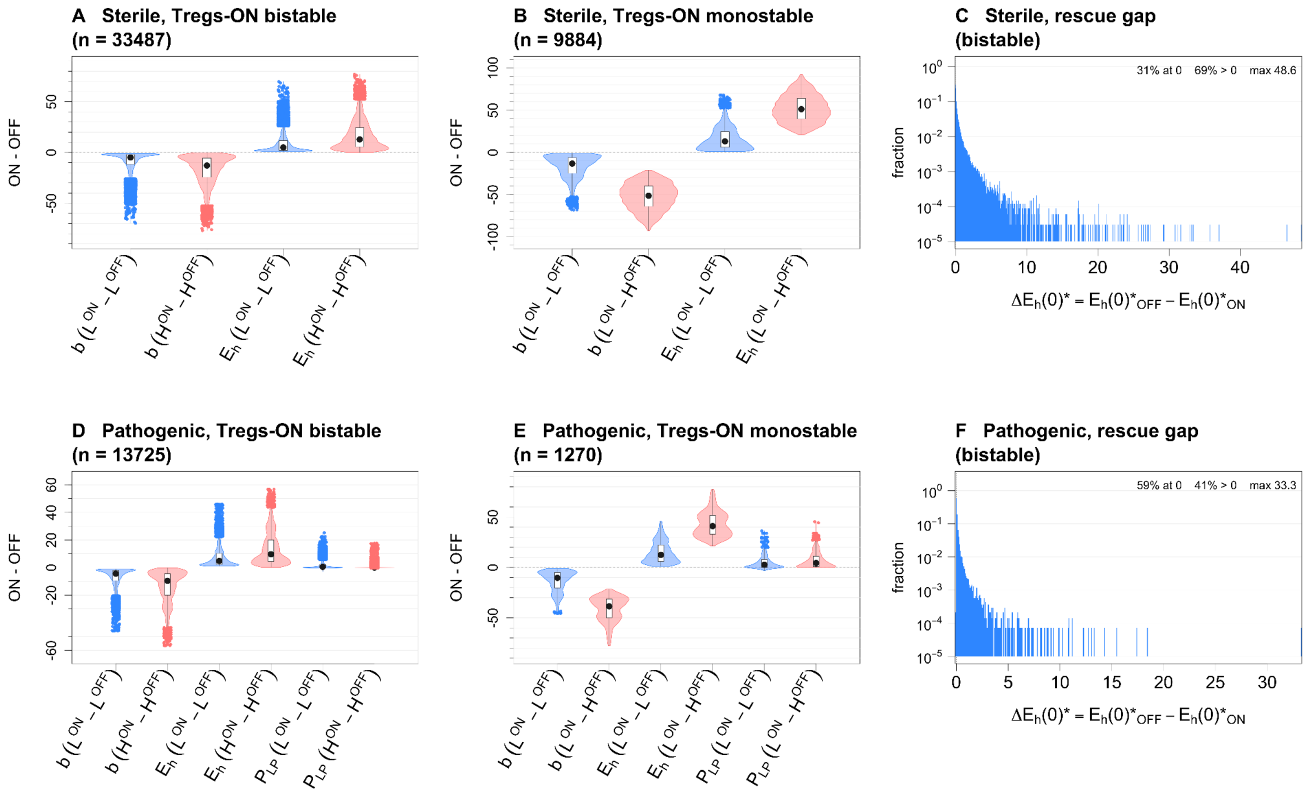

**Extended Data Figure 1. Tregs improve attractor outcomes and can widen the range of initial injuries from which recovery is possible.** Changes in the total burden (b), epithelial health ($E_h$) and, for pathogenic parameter sets, lamina-propria pathogen load ($P_{LP}$) following the introduction of Tregs. All comparisons are calculated as Tregs-ON minus Tregs-OFF. Negative changes in total burden and positive changes in epithelial health indicate an improvement. Distributions are shown as violin plots with overlaid box plots; blue denotes comparisons involving the low-burden attractor ($L^{ON}$-$L^{OFF}$), and red those involving the high-burden attractor ($H^{ON}-H^{OFF}$). Where the system remains bistable with Tregs, each attractor is compared with its corresponding attractor without Tregs. Where Tregs eliminate the high-burden attractor, the remaining low-burden attractor is compared separately with both Tregs-OFF attractors, as indicated by the axis labels. **(A)** Sterile parameter sets in the Treg-help class that remain bistable with Tregs (n=33,487). **(B)** Sterile parameter sets in the Treg-help class that become monostable with Tregs (n=9,884). **(D)** Pathogenic parameter sets in the Treg-help class that remain bistable (n=13,725). **(E)** Pathogenic Treg-help parameter sets that become monostable (n=1,270). **(C, F)** Distributions of the rescue gap for parameter sets that remain bistable with Tregs, shown separately for **(C)** the sterile and **(F)** the pathogenic Treg-help classes. The critical initial epithelial health threshold ($E_h(0)*_{OFF}$ for Tregs-OFF, $E_h(0)*_{ON}$ for Tregs-ON), separates the basins of attraction of the low- and high-burden attractors. The rescue gap measures the shift in this threshold caused by Tregs, defined as $\Delta E_h(0)*=E_h(0)*_{OFF}-E_h(0)*_{ON}$. A positive gap therefore means that the low-burden attractor can be reached from a more severe initial injury with Tregs. Thresholds are located by bisection to a resolution of $10/2^7=0.078125$ units of $E_h(0)$, so a zero gap indicates that the thresholds are indistinguishable at this resolution. Each histogram bin is one bisection step wide, and the fraction of parameter sets is shown on a logarithmic scale to retain the rare large gaps. In the sterile Treg-help class, 69% of gaps are positive and 31% are zero, with a maximum of 48.6 units. In the pathogenic Treg-help class, 41% are positive and 59% are zero, with a maximum of 33.3 units; three additional parameter sets have a gap of −0.078125, corresponding to a one-step shift in the opposite direction. No rescue gap is plotted for parameter sets that become monostable with Tregs because every initial injury level reaches the low-burden attractor (rescued).

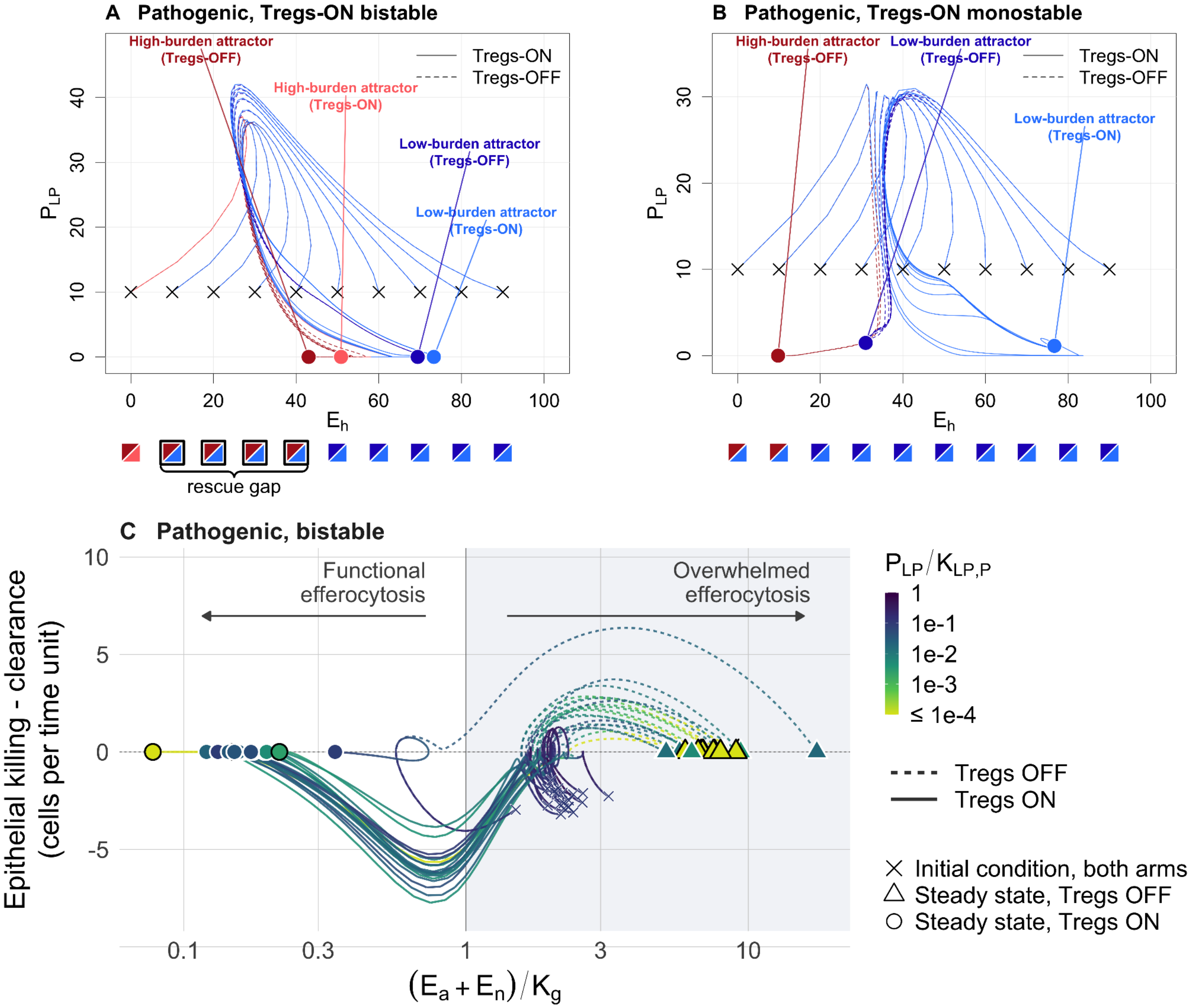


**Extended Data Figure 2. In the pathogenic branch, Tregs lower the burden of both attractors, widen the range of injury from which the epithelium recovers, and allow overwhelmed efferocytosis to recover, generally at a cost to pathogen control. (A, B)** Phase portraits of two pathogenic ($r_P>0$) parameter sets from the Treg-help class, drawn in the ($E_h$, $P_{LP}$) plane, the plane of the total burden. **(A)** A bistable parameter set where both attractors persist with Tregs and both move to higher epithelial health, and **(B)** a monostable parameter set where the high-burden attractor is no longer reached from any level of initial injury with Tregs. Trajectories are integrated from ten initial values of epithelial health $E_h(0)=\{0, 10, 20, 30, 40, 50, 60, 70, 80, 90\}$ (black crosses, drawn at the initial pathogen load $P_{LP}=10$). Solid lines, Tregs intact (Tregs-ON); dashed lines, Tregs disabled (Tregs-OFF). Line color indicates the attractor each trajectory reaches, and filled large circles the attractors themselves (blue, lower-burden; red, higher-burden; darker shades for Tregs OFF). Under each initial condition is a small square split on its bottom-left/top-right diagonal: the upper-left half is the attractor reached with Tregs OFF and the lower-right half the attractor reached with Tregs ON, in the same colors. In (A), a black outline marks the initial conditions inside the rescue gap. **(C)** The balance between epithelial killing and debris clearance, for pathogenic parameter sets that are bistable both with Tregs (Tregs-ON) and without Tregs (Tregs-OFF), restricted to the Treg-help class and to a rescue gap of at least 2, of which a random

20 are drawn. Each pair of trajectories starts from a single initial condition inside the rescue gap (crosses), identical with and without Tregs, so that the Tregs-OFF system starts in the basin of the high-burden attractor and the Tregs-ON system in the basin of the low-burden attractor; each is then integrated to its steady state (triangles without Tregs, circles with Tregs). Dashed lines, Tregs-OFF; solid lines, Tregs-ON. The horizontal axis shows total cell debris ($E_a+E_n$) relative to half-saturation load $K_g$, on a log scale. The vertical axis shows the rate of change in the total cell debris $d(E_a+E_n)/dt$, formulated as epithelial killing minus clearance. Trajectories and markers are colored by lamina-propria pathogen load relative to its carrying capacity, $P_{LP}/K_{LP,P}$. Shading marks overwhelmed efferocytosis ($(E_a+E_n)>K_g$) and the unshaded region marks functional efferocytosis ($(E_a+E_n)<K_g$). The corresponding sterile analysis is shown in Fig. 3C.

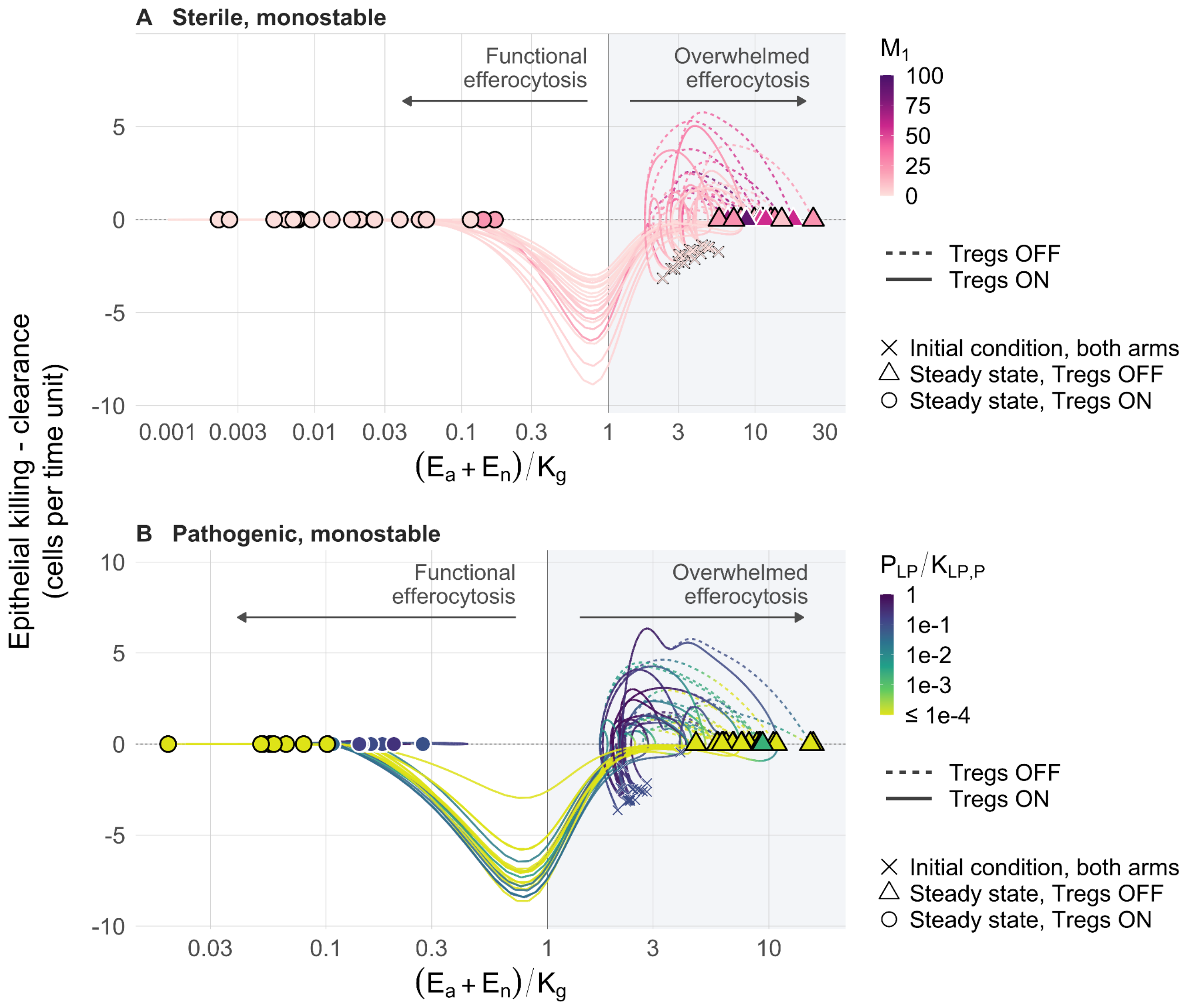


**Extended Data Figure 3. Tregs also restore functional efferocytosis when their inclusion eliminates the high-burden attractor.** As in Fig. 3C and Extended Data Fig. 2C, trajectories show the balance between epithelial killing and debris clearance, here for parameter sets that are bistable without Tregs but become monostable with Tregs. Each panel overlays both arms: dashed lines, Tregs-OFF; solid lines, Tregs-ON. Each pair of trajectories starts from a single initial condition, identical with and without

Tregs, set to half the initial epithelial health the Tregs-OFF system needs to recover ($Eh(0)=Eh(0)^*{}_{OFF}/2$; crosses), so that the Tregs-OFF system starts in the basin of the high-burden attractor and the Tregs-ON system in the basin of the low-burden attractor; each is then integrated to its steady state (triangles without Tregs, circles with Tregs). The horizontal axis shows total cell debris ($E_a+E_n$) relative to half-saturation load $K_g$, on a log scale, and the vertical axis the rate of change in the total cell debris $d(E_a+E_n)/dt$, formulated as epithelial killing minus clearance. Shading marks overwhelmed efferocytosis ($(E_a+E_n)>K_g$) and the unshaded region marks functional efferocytosis ($(E_a+E_n)<K_g$). **(A)** Sterile Treg-help parameter sets, trajectories and markers colored by activated macrophages $M_1$. **(B)** Pathogenic Treg-help parameter sets, colored by lamina-propria pathogen load relative to its carrying capacity, $P_{LP}/K_{LP,P}$. Twenty parameter sets are drawn at random in each panel. In both panels all 20 Tregs-OFF trajectories settle above $K_g$ and all 20 Tregs-ON trajectories below it.

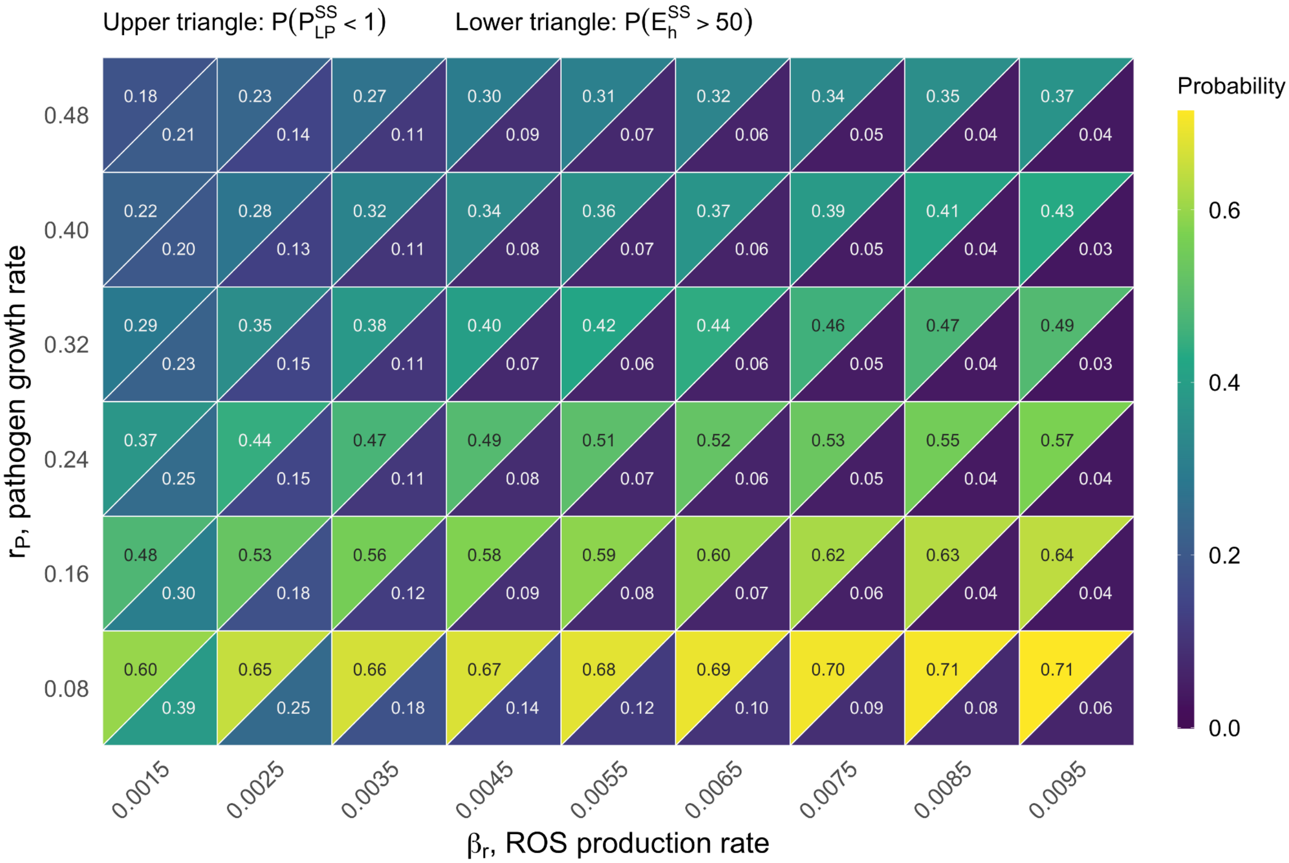


**Extended Data Figure 4. Stronger innate responses improve pathogen control at an increasing cost to epithelial health as the pathogen growth rate increases.** Steady-state outcomes without Tregs across different levels of innate aggression (proxied by the ROS production rate $\beta_r$; horizontal axis) and pathogen growth rate $r_P$ (vertical axis). Each grid cell is divided diagonally into two triangles, shown on a common probability scale. The upper triangle gives the probability that lamina-propria pathogen load at steady state is below 1 unit ($P(P_{LP}^{SS}<1)$, or 1% of its carrying capacity); the lower triangle gives the probability that epithelial health exceeds half its intact level ($P(E_h^{SS}>50)$). The values within each triangle report the corresponding probability. To isolate the effect of $\beta_r$, we keep only the parameter sets and $r_P$

values for which the system without Tregs is bistable, with a single threshold in $E_h(0)$ separating its two attractors at all nine $\beta_r$ levels (12,211 such combinations, giving 109,899 parameter sets), so that each row compares the same combinations across $\beta_r$. As $\beta_r$ rises from 0.0015 to 0.0095, $P(P_{LP}^{SS}<1)$ increases in every row, while $P(E_h^{SS}>50)$ decreases. At higher $r_P$, stronger innate responses (higher $\beta_r$) are required for comparable pathogen control, with a greater cost to epithelial health. For example, to achieve the $P(P_{LP}<1)$ of 0.37 at $r_P=0.24$, $\beta_r$ needs to increase from 0.0015 to 0.0095 at $r_P=0.48$, which in turn is paid in epithelial health, decreasing $P(E_h>50)$ from 0.25 to 0.04.

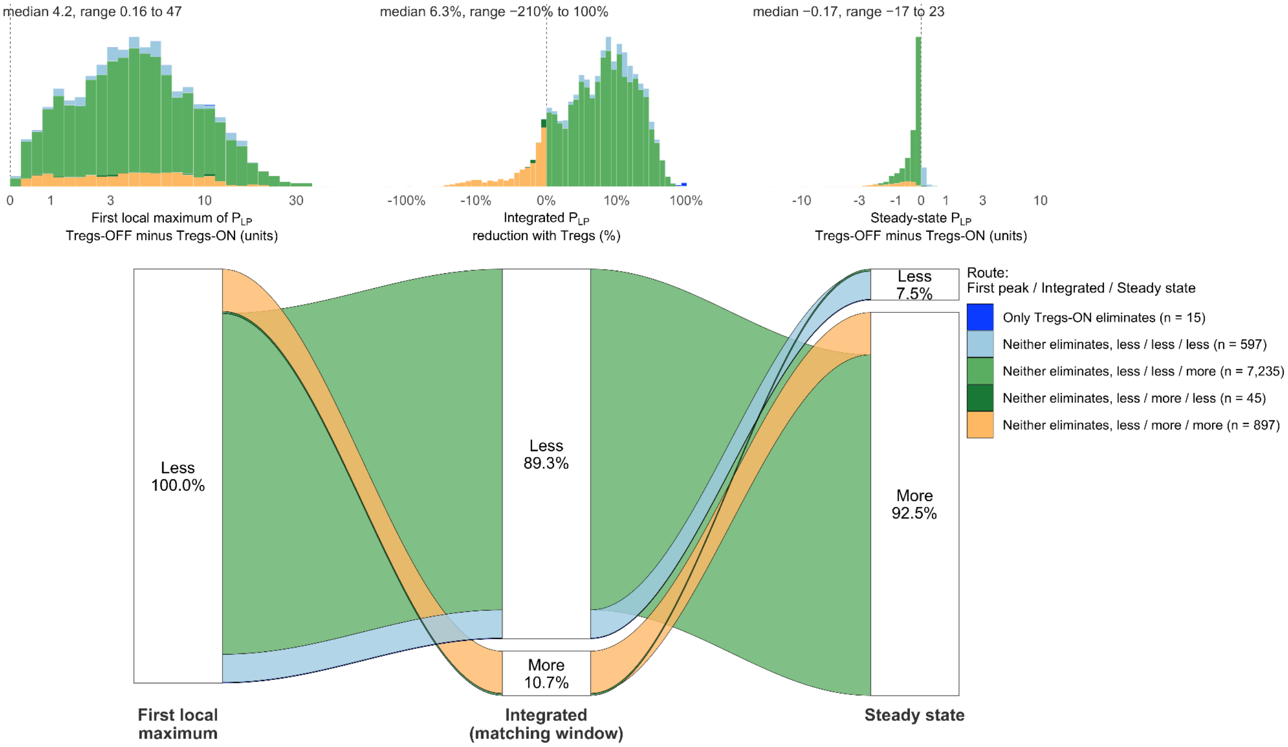


**Extended Data Figure 5. At matched cumulative epithelial damage, Tregs reduce the first pathogen peak in every simulation, but the benefit does not always persist to steady state.** The same 8,789 damage-matched comparisons as in Fig. 4 are classified by pathogen control at three stages: the first local maximum of lamina-propria pathogen load ($P_{LP}$), the cumulative load integrated over the matching window $[0, t_{match}]$, and the residual load at steady state. Each comparison is between Tregs-OFF at the original ROS production rate $\beta_r$ and Tregs-ON at the adjusted rate $\beta_r^*$, iteratively calculated to match cumulative epithelial damage. At each stage, a simulation is classified according to whether pathogen load is lower or higher with Tregs. In the lower panel, ribbons trace individual simulations through these three classifications, with ribbon color indicating the complete sequence of outcomes; the adjacent bars give the fraction of simulations in each class. Above each stage, histograms show the distribution of the corresponding difference, stacked by the same outcome sequence color. For the first peak and steady state, differences are expressed in absolute $P_{LP}$ units for Tregs-OFF minus Tregs-ON; for the integrated load, the difference is expressed as a percentage reduction with Tregs-ON relative to Tregs-OFF. Positive values indicate fewer pathogens with Tregs. Histograms use symmetric logarithmic axes with a bin boundary at zero, and annotations report the median and range. The first pathogen peak is lower with Tregs in all 8,789 simulations. The subsequent trajectories divide into five routes. In 15 simulations, only Tregs-ON at $\beta_r^*$ clears the pathogen (blue), and all three measures (First peak /

Integrated / Steady state) favor Tregs. Among the 8,774 simulations in which the pathogen persists in both systems, 597 have fewer pathogens with Tregs at all three stages (light blue); 7,235 have a lower first peak and cumulative load but a higher steady-state load (green); 897 have a lower first peak but higher cumulative and steady-state loads (orange); and 45 have a lower first peak and steady-state load but a higher cumulative load (dark green). Overall, cumulative load is lower with Tregs in 89.3% of simulations, whereas steady-state load is higher in 92.5%. The orange and dark-green routes illustrate that a lower first peak does not necessarily imply a lower cumulative and/or a lower steady-state pathogen burden over the matching window.

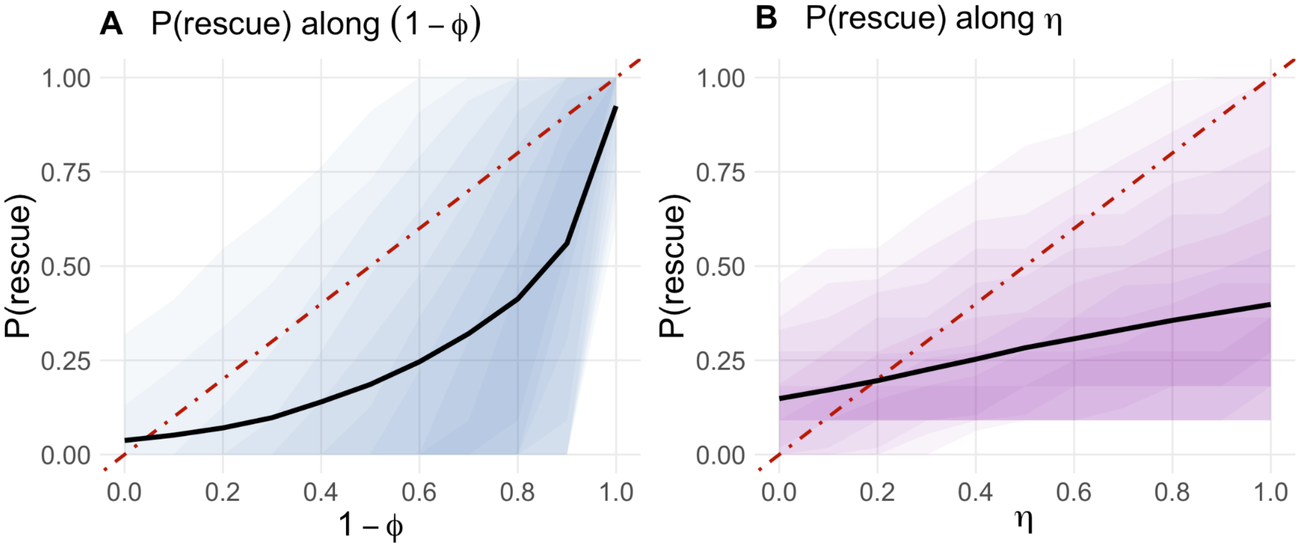


**Extended Data Figure 6. Averaging unaligned curves blurs the sharp transition along phenotypic stability.** The same 440 simulations and $11 \times 11$ grid of phenotypic stability ($1-\varphi$) and antigen specificity ($\eta$) as in Figs. 5E and 5F are plotted against their original parameter values, without midpoint alignment. For each simulation, the probability of rescue, P(rescue), is averaged over the other parameter to give a marginal response along **(A)** phenotypic stability ($1-\varphi$) and **(B)** antigen specificity ($\eta$). The solid black line shows the mean across simulations. Nine nested central quantile bands, from the 5th–95th to the 45th–55th percentiles, show the variation between simulations, with darker shading towards the median. The red dot-dashed diagonal is the identity reference line, $P(\text{rescue})=1-\varphi$ in **(A)** and $P(\text{rescue})=\eta$ in **(B)**. The mean of the unaligned curves rises sharply near full stability in **(A)**, whereas it increases more gradually along specificity in **(B)**. However, individual stability curves reach halfway between their own minimum and maximum rescue probabilities at different parameter values (Figs. 5A-D), so averaging without alignment blurs their sharp transitions. The midpoint-aligned curves in Figs. 5E and 5F better preserve the typical response shape and reveal the stronger threshold-like dependence on phenotypic stability.

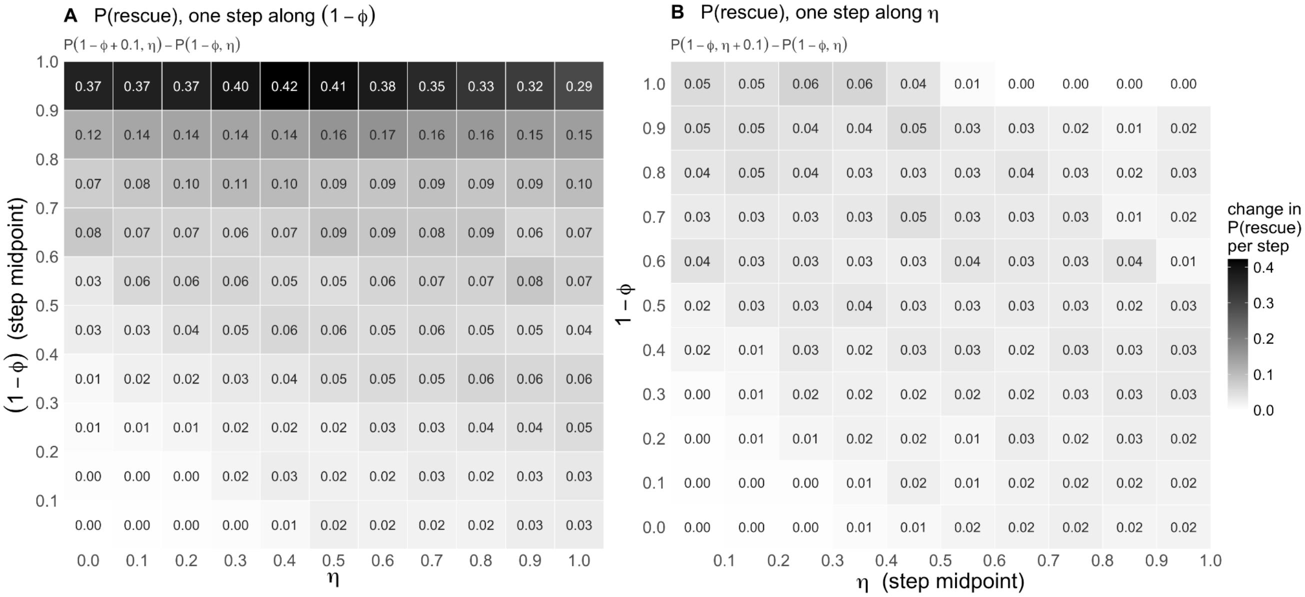


**Extended Data Figure 7. Phenotypic stability produces sharper gains in rescue probability than antigen specificity.** The same 440 simulations and $11 \times 11$ grid as in Fig. 5 are used throughout. **(A, B)** Heatmaps show the change in mean rescue probability, P(rescue), for a single 0.1-unit increase in one parameter while the other is held fixed. **(A)** The change for an increase in phenotypic stability $(1-\varphi)$, plotted at the midpoint of each stability step for each fixed antigen specificity $\eta$. **(B)** The change for an increase in antigen specificity $\eta$, plotted at the midpoint of each specificity step for each fixed stability level. Both panels share a grayscale, with darker cells indicating larger gains; the values are printed within the cells. The final stability step, from $1-\varphi=0.9$ to 1, produces the largest changes in **(A)**, between 0.29 and 0.42 across $\eta$. By contrast, no single step in specificity increases rescue probability by more than 0.07 anywhere in **(B)**.

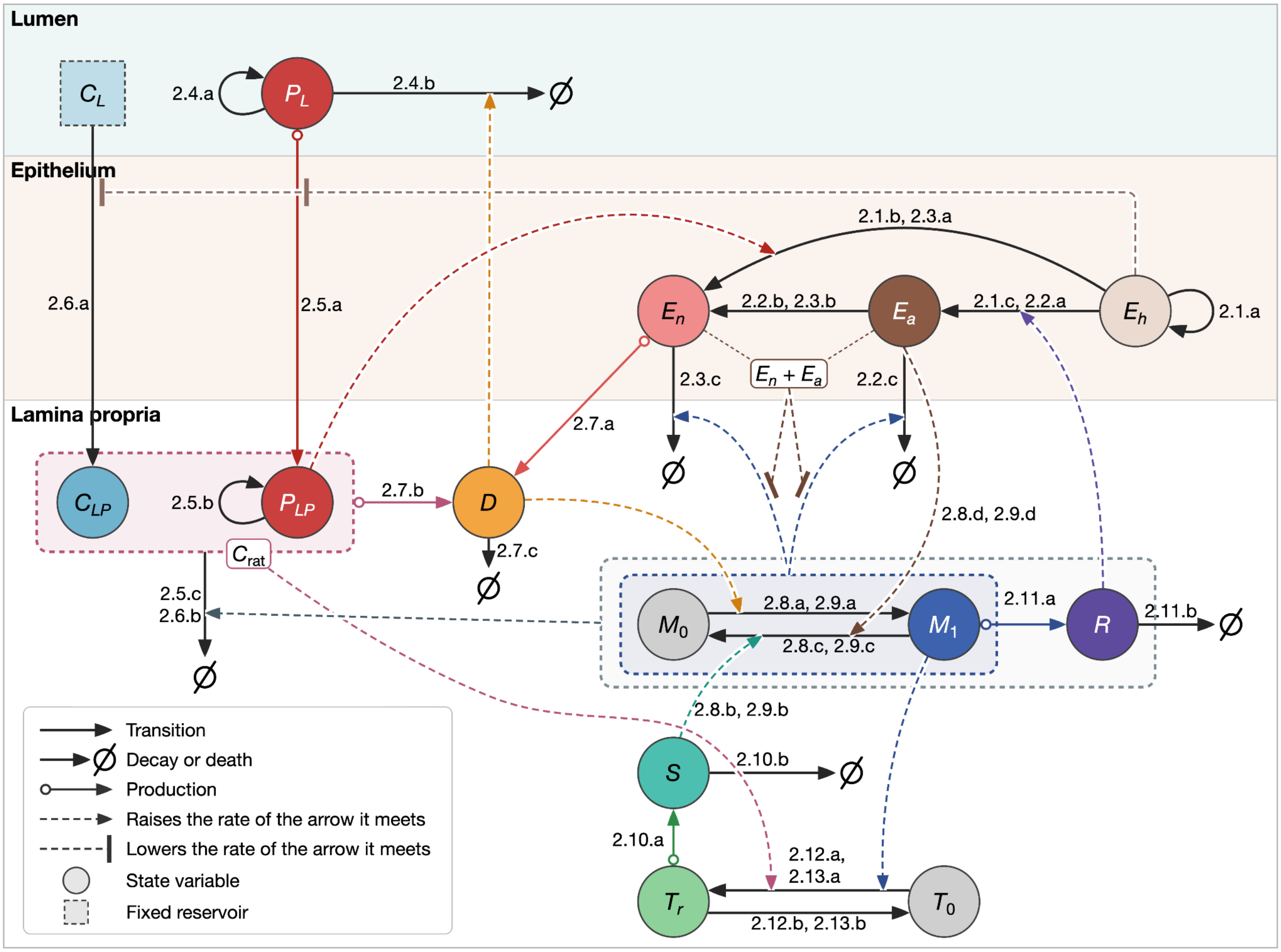


**Extended Data Figure 8. Compartmental diagram of the model.** Each circle is a state variable of the differential equation system (Eqns. 2.1–2.13), and the dashed square is the fixed reservoir of luminal commensals, $C_L$. Variables are arranged by anatomical layer: lumen, epithelium and lamina propria (LP). A solid arrow that ends at another state variable is a transition between compartments, one that returns to its own circle is growth or renewal, and one that ends at ∅ is decay or death; an open circle at the tail marks a production term, whose source is not consumed. A dashed arrow ending in an arrowhead raises the rate of the arrow it meets, and a dashed line ending in a bar lowers it. Dashed rectangles pool variables that act together: LP commensals and pathogens ($C_{LP}$, $P_{LP}$), which jointly produce the danger signals and are killed at a common rate; resting and activated macrophages ($M_0$, $M_1$), which together clear apoptotic and necrotic epithelial cells; and macrophages together with reactive oxygen species ($M_0$, $M_1$, R), which kill LP microbes. The $E_n$+$E_a$ box represents the total cell debris, which lowers the efferocytic clearance rate (Eqn. 1.1), and $C_{rat}$ represents the commensal fraction of LP microbes (Eqn. 1.4). Each arrow is labeled equation.term: the number is that of the differential equation and the letter is the position of the term on its right-hand side. An arrow that leaves one state variable and enters another carries one index from each of the two equations. Every term is listed explicitly in Extended Data Table 2, including the elements that carry no index. The antigen specificity and phenotypic stability analysis is not represented in this diagram.

**Extended Data Table 1. Model parameters.** Fixed, swept, and kinetic parameters of the model. Sampled kinetic parameters were drawn by Latin hypercube sampling, log-uniformly within the ranges shown except w, which is uniform. The full grid of $Kg \times \beta_r \times r_P \times E_h(0) \times \theta$ ($7 \times 9 \times 7 \times 11 \times 2 = 9,702$ combinations) was applied to every sampled kinetic vector. $\varphi$ and $\eta$ take their baseline Treg values ($\varphi=0$, $\eta=1$) in every analysis except Fig. 5 and Extended Data Figs. 6 and 7.

| Symbol | Definition | Value or range | Unit | Sampling |
|---|---|---|---|---|
| **Fixed parameters** | | | | |
| $K_E$ | Level of epithelial health; $E_h=K_E$ is a fully intact epithelium. | 100 | cells | Fixed |
| $K_M$, $K_T$ | Macrophage and Treg pool sizes ($M_0 + M_1=K_M$, $T_0 + T_r=K_T$) | 100, 100 | cells | Fixed |
| $K_{L,P}$ | Luminal pathogen carrying capacity | 1000 | microbes | Fixed |
| $K_{LP,P}$ | Lamina-propria pathogen carrying capacity | 100 | microbes | Fixed |
| $K_{LP,C}$ | Lamina-propria commensal carrying capacity | 100 | microbes | Fixed |
| $C_L$ | Luminal commensal reservoir | 1000 | microbes | Fixed |
| $\varepsilon$ | Maximal efferocytosis rate per macrophage | $4.5 \times 10^{-3}$ | $cell^{-1}\ t^{-1}$ | Fixed |
| $\varepsilon_0$ | Minimum efferocytosis rate per macrophage, at saturating debris load | $2 \times 10^{-4}$ | $cell^{-1}\ t^{-1}$ | Fixed |
| $n_g$ | Hill exponent of the efferocytosis function g | 4 | — | Fixed |
| **Sweep parameters (grid applied to every kinetic parameter set)** | | | | |
| $K_g$ | Debris load at which efferocytosis efficiency is halfway between $\varepsilon$ and $\varepsilon_0$ | 15, 20, 25, 30, 35, 40, 45 | cells | Grid, 7 levels |
| $\beta_r$ | ROS production rate per activated macrophage; the aggressiveness of the innate immune response | 0.0015 to 0.0095, step 0.001 | $ROS\ cell^{-1}\ t^{-1}$ | Grid, 9 levels |
| $r_P$ | Pathogen growth rate in lumen and lamina propria; $r_P=0$ is the sterile branch | 0, 0.08, 0.16, 0.24, 0.32, 0.40, 0.48 | $t^{-1}$ | Grid, 7 levels |
| $E_h(0)$ | Initial epithelial health; also represents the magnitude of the initial epithelial insult since it is translated to necrotic debris at t=0, $E_n(0)=K_E - E_h(0)$ | 0, 10, …, 90, 99 | cells | Grid, 11 levels |
| $\theta$ | Treg switch: $\theta=0$ is Tregs-OFF (no Treg activation), $\theta=1$ is Tregs-ON. | 0, 1 | — | Grid, 2 levels |
| **Kinetic parameters** | | | | |
| $\kappa_E$ | Epithelial regeneration rate | 0.05–0.15 | $t^{-1}$ | LHS, log-uniform |
| $\tau_r$ | Rate of damage to the epithelium by ROS (apoptosis) | 0.05–0.50 | $ROS^{-1}\ t^{-1}$ | LHS, log-uniform |
| $\tau_{P,B}$ | Rate of damage to the epithelium by lamina-propria pathogens (necrosis) | 0.05–0.50 | $t^{-1}$ | LHS, log-uniform |
| $\mu_{Ea}$ | Secondary necrosis rate of apoptotic cells | 0.05–0.95 | $t^{-1}$ | LHS, log-uniform |
| $\mu_R$ | ROS decay rate | 0.05–0.50 | $t^{-1}$ | LHS, log-uniform |
| $\tau_{01}$ | Danger-signal-driven $M_1$ activation rate | 0.005–0.95 | $D^{-1}\ t^{-1}$ | LHS, log-uniform |
| $\tau_{10}$ | Suppressive-signal-driven $M_1$ deactivation rate | 0.005–0.95 | $S^{-1}\ t^{-1}$ | LHS, log-uniform |
| $\tau_{1,d}$ | Spontaneous $M_1$ deactivation rate | 0.005–0.95 | $t^{-1}$ | LHS, log-uniform |
| $\tau_{eff}$ | Efferocytosis-driven $M_1$ deactivation rate | 0.5–95 | — | LHS, log-uniform |
| $\tau_{t,a}$ | Treg activation rate | $5 \times 10^{-5}$ – $9.5 \times 10^{-3}$ | $cell^{-1}\ t^{-1}$ | LHS, log-uniform |
| $\tau_{t,d}$ | Treg deactivation rate (reversion to the resting state) | 0.005–0.95 | $t^{-1}$ | LHS, log-uniform |
| $\alpha_0$ | Rate of microbial clearance via engulfment (by $M_0$) | $5 \times 10^{-5}$ – $10^{-4}$ | $cell^{-1}\ t^{-1}$ | LHS, log-uniform |
| $\alpha_{1,e}$ | Rate of microbial clearance via engulfment (by $M_1$) | $10^{-4}$ – $5 \times 10^{-4}$ | $cell^{-1}\ t^{-1}$ | LHS, log-uniform |
| $\alpha_{1,r}$ | ROS-mediated microbial clearance rate | 0.05–0.95 | $ROS^{-1}\ t^{-1}$ | LHS, log-uniform |
| $\alpha_{AMP}$ | Antimicrobial-peptide (AMP) killing rate of luminal pathogens | 0.01–0.10 | $D^{-1}\ t^{-1}$ | LHS, log-uniform |
| $\gamma_{B,P}$ | Pathogen translocation rate into the lamina propria | 0.001–0.10 | $t^{-1}$ | LHS, log-uniform |
| $\gamma_{B,C}$ | Commensal translocation rate into the lamina propria | 0.001–0.10 | $t^{-1}$ | LHS, log-uniform |
| $\sigma_D$ | Danger-signal production rate | 0.05–0.95 | $D\ t^{-1}$ | LHS, log-uniform |

| | | | | |
|---|---|---|---|---|
| $\sigma_S$ | Suppressive-signal production rate | $5 \times 10^{-4}$ – $9.5 \times 10^{-3}$ | S $cell^{-1}$ $t^{-1}$ | LHS, log-uniform |
| $\tau_D$ | Danger-signal decay rate | 0.001–0.50 | $t^{-1}$ | LHS, log-uniform |
| $\tau_S$ | Suppressive-signal decay rate | 0.001–0.50 | $t^{-1}$ | LHS, log-uniform |
| w | Weight of the necrotic-debris term against the microbial term in danger-signal production | 0.05–0.95 | — | LHS, linear |
| $\varphi$ | Phenotypic instability: activated Tregs deactivate faster the stronger the danger signal; stability is reported as $1 - \varphi$ | 0 (baseline) to 1, step 0.1 | $t^{-1}$ | Fig. 5 grid |
| $\eta$ | Antigen specificity: probability per unit time that Treg activation reads the true commensal-to-pathogen fraction rather than a random value. | 1 (baseline) to 0, step 0.1 | — | Fig. 5 grid |

**Extended Data Table 2. Term-by-term index of the model equations.** In section “Term-by-term index of the model equations”, each shaded row gives one differential equation in full, with the state variable it describes. The rows below it give the terms of that equation in the order in which they appear on the right-hand side, with the sign each term carries in the equation. The column “Indexes” gives the corresponding labels of the term in Extended Data Fig. 8, and “Arrow in the figure” indicates the arrow that carries the index. The normalizing constants $K_{Ea}$ and $K_{En}$ (Eqns. 1.2, 1.3) and the saturation factors $(1-P_{LP}/K_{LP,P})$ and $(1-C_{LP}/K_{LP,C})$ of the translocation terms are part of the indexed terms and have no symbol of their own in the figure. In section “Elements of Extended Data Fig. 8 that carry no index”, elements that do not correspond to a term in the differential equation system (Eqns. 2.1–2.13) are listed. Each shows a quantity that scales the rate of the arrow it points to. “Acts on terms” lists those arrows by their indexes, and “Defined in” gives the equation that defines the quantity, where there is one. The two dashed arrows onto $M_1 \rightarrow M_0$ are terms themselves (2.8.b/2.9.b and 2.8.d/2.9.d) and appear in the first section.

| **Term-by-term index of the model equations** | | | |
| --- | --- | --- | --- |
| **Indexes** | **Term** | **Process** | **Arrow in the figure** |
| **2.1** | $\frac{dE_h}{dt} = \kappa_E (K_E - E_h) \ldots$<br>$- (\tau_{P,B} \frac{P_{LP}}{K_{LP,P}} + \tau_r R) E_h$ | **Healthy epithelium** | – |
| 2.1.a | $+ \kappa_E (K_E - E_h)$ | Renewal of healthy epithelium | Loop on $E_h$ |
| 2.1.b, 2.3.a | $- \tau_{P,B} \frac{P_{LP}}{K_{LP,P}} E_h$ | Necrosis caused by LP pathogens | $E_h \rightarrow E_n$ |
| 2.1.c, 2.2.a | $- \tau_r R E_h$ | Apoptosis caused by ROS | $E_h \rightarrow E_a$ |
| **2.2** | $\frac{dE_a}{dt} = \tau_r R E_h - \mu_{Ea} E_a \ldots$<br>$- g[E_a + E_n](M_0 + M_1) E_a$ | **Apoptotic epithelium** | – |
| 2.2.a, 2.1.c | $+ \tau_r R E_h$ | Apoptosis caused by ROS | $E_h \rightarrow E_a$ |
| 2.2.b, 2.3.b | $- \mu_{Ea} E_a$ | Secondary necrosis of apoptotic cells | $E_a \rightarrow E_n$ |
| 2.2.c | $- g[E_a + E_n](M_0 + M_1) E_a$ | Efferocytosis of apoptotic cells | $E_a \rightarrow \varnothing$ |
| **2.3** | $\frac{dE_n}{dt} = \tau_{P,B} \frac{P_{LP}}{K_{LP,P}} E_h + \mu_{Ea} E_a \ldots$<br>$- g[E_a + E_n](M_0 + M_1) E_n$ | **Necrotic epithelium** | – |
| 2.3.a, 2.1.b | $+ \tau_{P,B} \frac{P_{LP}}{K_{LP,P}} E_h$ | Necrosis caused by LP pathogens | $E_h \rightarrow E_n$ |
| 2.3.b, 2.2.b | $+ \mu_{Ea} E_a$ | Secondary necrosis of apoptotic cells | $E_a \rightarrow E_n$ |
| 2.3.c | $- g[E_a + E_n](M_0 + M_1) E_n$ | Clearance of necrotic cells by macrophages | $E_n \rightarrow \varnothing$ |
| **2.4** | $\frac{dP_L}{dt} = P_L r_P (1 - \frac{P_L}{K_{L,P}}) \ldots$<br>$- \alpha_{AMP} D P_L$ | **Luminal pathogens** | – |
| 2.4.a | $+ P_L r_P (1 - \frac{P_L}{K_{L,P}})$ | Logistic growth in the lumen | Loop on $P_L$ |

| | | | |
|---|---|---|---|
| 2.4.b | $- \alpha_{AMP} \; D \; P_L$ | Killing by antimicrobial peptides | $P_L \rightarrow \varnothing$ |
| **2.5** | $\frac{d P_{LP}}{dt} = P_L \gamma_{B,P} (1 - \frac{E_h}{K_E})(1 - \frac{P_{LP}}{K_{LP,P}}) \; \ldots$<br>$+ \; P_{LP} r_P (1 - \frac{P_{LP}}{K_{LP,P}}) \; \ldots$<br>$- \; P_{LP} (\alpha_0 M_0 + \alpha_{1,e} M_1 + \alpha_{1,r} \; R)$ | **LP pathogens** | – |
| 2.5.a | $+ \; P_L \gamma_{B,P} (1 - \frac{E_h}{K_E})(1 - \frac{P_{LP}}{K_{LP,P}})$ | Translocation of pathogens across the epithelium | $P_L \rightarrow P_{LP}$ (open-circle tail) |
| 2.5.b | $+ \; P_{LP} r_P (1 - \frac{P_{LP}}{K_{LP,P}})$ | Logistic growth in the LP | Loop on $P_{LP}$ |
| 2.5.c, 2.6.b | $- \; P_{LP} (\alpha_0 M_0 + \alpha_{1,e} M_1 + \alpha_{1,r} \; R)$ | Killing by resting and activated macrophages and by ROS | LP microbe box $\rightarrow \varnothing$ |
| **2.6** | $\frac{d C_{LP}}{dt} = C_L \gamma_{B,C} (1 - \frac{E_h}{K_E})(1 - \frac{C_{LP}}{K_{LP,C}}) \; \ldots$<br>$- \; C_{LP} (\alpha_0 M_0 + \alpha_{1,e} M_1 + \alpha_{1,r} \; R)$ | **LP commensals** | – |
| 2.6.a | $+ \; C_L \gamma_{B,C} (1 - \frac{E_h}{K_E})(1 - \frac{C_{LP}}{K_{LP,C}})$ | Translocation of commensals across the epithelium | $C_L \rightarrow C_{LP}$ |
| 2.6.b, 2.5.c | $- \; C_{LP} (\alpha_0 M_0 + \alpha_{1,e} M_1 + \alpha_{1,r} \; R)$ | Killing by resting and activated macrophages and by ROS | LP microbe box $\rightarrow \varnothing$ |
| **2.7** | $\frac{dD}{dt} = \sigma_D ( w \; \frac{E_n}{E_n + K_{En}} \; \ldots$<br>$+ \; (1 - w) \; \frac{P_{LP} + C_{LP}}{K_{LP,P} + K_{LP,C}} ) \; - \; \tau_D \; D$ | **Danger signal** | – |
| 2.7.a | $+ \; \sigma_D \; w \; \frac{E_n}{E_n + K_{En}}$ | Danger signal from necrotic debris (DAMPs) | $E_n \rightarrow D$ (open-circle tail) |
| 2.7.b | $+ \; \sigma_D (1 - w) \; \frac{P_{LP} + C_{LP}}{K_{LP,P} + K_{LP,C}}$ | Danger signal from LP microbes (MAMPs) | LP microbe box $\rightarrow D$ (open-circle tail) |
| 2.7.c | $- \; \tau_D \; D$ | Decay of the danger signal | $D \rightarrow \varnothing$ |
| **2.8** | $\frac{d M_0}{dt} = - \tau_{01} \; D \; M_0 \; \ldots$<br>$+ \; \tau_{10} \; S \; M_1 \; + \; \tau_{1,d} M_1 \; \ldots$<br>$+ \; \tau_{eff} \, g[E_a + E_n] E_a M_1$ | **Resting macrophages** | – |
| 2.8.a, 2.9.a | $- \; \tau_{01} \; D \; M_0$ | Activation by the danger signal | $M_0 \rightarrow M_1$ |
| 2.8.b, 2.9.b | $+ \; \tau_{10} \; S \; M_1$ | Deactivation by the suppressive signal | Dashed arrow from S onto $M_1 \rightarrow M_0$ |
| 2.8.c, 2.9.c | $+ \; \tau_{1,d} M_1$ | Spontaneous deactivation | $M_1 \rightarrow M_0$ |
| 2.8.d, 2.9.d | $+ \; \tau_{eff} \, g[E_a + E_n] E_a M_1$ | Deactivation driven by efferocytosis of apoptotic cells | Dashed arrow from $E_a$ onto $M_1 \rightarrow M_0$ |
| **2.9** | $\frac{d M_1}{dt} = \tau_{01} \; D \; M_0 \; \ldots$<br>$- \; \tau_{10} \; S \; M_1 \; - \; \tau_{1,d} M_1 \; \ldots$<br>$- \; \tau_{eff} \, g[E_a + E_n] E_a M_1$ | **Activated macrophages** | – |
| 2.9.a, 2.8.a | $+ \; \tau_{01} \; D \; M_0$ | Activation by the danger signal | $M_0 \rightarrow M_1$ |

| | | | |
|---|---|---|---|
| 2.9.b, 2.8.b | $- \tau_{10} \; S \; M_1$ | Deactivation by the suppressive signal | Dashed arrow from S onto $M_1 \rightarrow M_0$ |
| 2.9.c, 2.8.c | $- \tau_{1,d} M_1$ | Spontaneous deactivation | $M_1 \rightarrow M_0$ |
| 2.9.d, 2.8.d | $- \tau_{eff} \, g[E_a + E_n] E_a M_1$ | Deactivation driven by efferocytosis of apoptotic cells | Dashed arrow from $E_a$ onto $M_1 \rightarrow M_0$ |
| **2.10** | $\frac{dS}{dt} = \sigma_S T_r - \tau_S \; S$ | **Suppressive signal** | – |
| 2.10.a | $+ \sigma_S T_r$ | Production by active Tregs | $T_r \rightarrow S$ (open-circle tail) |
| 2.10.b | $- \tau_S \; S$ | Decay of the suppressive signal | $S \rightarrow \varnothing$ |
| **2.11** | $\frac{dR}{dt} = \beta_r M_1 - \mu_R \; R$ | **Reactive oxygen species** | – |
| 2.11.a | $+ \beta_r M_1$ | Production by activated macrophages | $M_1 \rightarrow R$ (open-circle tail) |
| 2.11.b | $- \mu_R \; R$ | Decay of ROS | $R \rightarrow \varnothing$ |
| **2.12** | $\frac{d T_0}{dt} = -\theta \tau_{t,a} M_1 C_{rat} T_0 + \tau_{t,d}^{D} T_r$ | **Resting Tregs** | – |
| 2.12.a, 2.13.a | $- \theta \tau_{t,a} M_1 C_{rat} T_0$ | Treg activation | $T_0 \rightarrow T_r$ |
| 2.12.b, 2.13.b | $+ \tau_{t,d}^{D} T_r$ | Treg deactivation | $T_r \rightarrow T_0$ |
| **2.13** | $\frac{d T_r}{dt} = \theta \tau_{t,a} M_1 C_{rat} T_0 - \tau_{t,d}^{D} T_r$ | **Active Tregs** | – |
| 2.13.a, 2.12.a | $+ \theta \tau_{t,a} M_1 C_{rat} T_0$ | Treg activation | $T_0 \rightarrow T_r$ |
| 2.13.b, 2.12.b | $- \tau_{t,d}^{D} T_r$ | Treg deactivation | $T_r \rightarrow T_0$ |

**Elements of Extended Data Fig. 8 that carry no index**

| Element in the figure | What it stands for | Acts on terms | Defined in |
|---|---|---|---|
| Dashed lines from $E_h$ to $C_L \rightarrow C_{LP}$ and $P_L \rightarrow P_{LP}$ (bar end) | Barrier factor $(1 - E_h/K_E)$ in the translocation terms | 2.5.a, 2.6.a | – |
| Dashed arrow from $P_{LP}$ to $E_h \rightarrow E_n$ | Factor $P_{LP}/K_{LP,P}$ in the necrosis term | 2.1.b, 2.3.a | – |
| Dashed arrow from R to $E_h \rightarrow E_a$ | Factor R in the apoptosis term | 2.1.c, 2.2.a | – |
| Dashed arrows from the ($M_0$, $M_1$) box to $E_n \rightarrow \varnothing$ and $E_a \rightarrow \varnothing$ | Factor $(M_0 + M_1)$ in the clearance of dead cells | 2.2.c, 2.3.c | – |
| Dashed arrows from $E_n + E_a$ box to $E_n \rightarrow \varnothing$ and $E_a \rightarrow \varnothing$ (bar end) | Clearance rate $g[E_a + E_n]$, which falls as dead cells accumulate; the bars sit on the dashed arrows from the $M_0/M_1$ box | 2.2.c, 2.3.c | Eqn. 1.1 |
| Dashed arrows from D to $P_L \rightarrow \varnothing$ and $M_0 \rightarrow M_1$ | Factor D in AMP killing and in macrophage activation | 2.4.b, 2.8.a, 2.9.a | – |
| Dashed arrow from the outer box ($M_0$, $M_1$, R) to ($C_{LP}$, $P_{LP}$) $\rightarrow \varnothing$ | Killing rate $\alpha_0 M_0 + \alpha_{1e} M_1 + \alpha_{1r} R$ of LP microbes | 2.5.c, 2.6.b | – |
| Dashed arrow from $M_1$ to Treg activation $T_0 \rightarrow T_r$ | Factor $M_1$ in the activation term | 2.12.a, 2.13.a | – |
| Dashed arrow from $C_{rat}$ box to Treg activation $T_0 \rightarrow T_r$ | Commensal fraction of LP microbes in the activation term | 2.12.a, 2.13.a | Eqn. 1.4 |
