## Supplementary Information for "Ancestral Tregs may have evolved before adaptive immunity in jawed vertebrates: a modeling study"

*Corresponding author. Email: burcu.tepekule@unibas.ch
[a] BT and LM contributed to this work equally
[b] VM, RDK, and CJEM contributed to this work equally


**The file includes (in order):**


Supplementary Note “Tregs provide lasting resilience against diverse forms of perturbation”
Supplementary Figure 1
Supplementary Note “Experimental strategies for testing the effects of phenotypic stability and antigen discrimination”
Supplementary Note “When Tregs are harmful”
Supplementary Figures 2-3


### Tregs provide lasting resilience against diverse forms of perturbation

In Fig. 3, the widening of the resolving basin was measured along a single axis, the initial epithelial health $E_h(0)$. We now ask whether Tregs widen the resolving basin in other directions as well. For each parameter set in the Treg-help class, we locate the basin boundary (separatrix) by varying one initial state variable at a time while holding the others fixed. We then measure how much further that state variable can be displaced before the outcome shifts from the low-burden to the high-burden attractor with Tregs than without (see Methods). Supplementary Fig. 1A shows one sterile parameter set along the necrotic load $E_n$, with both separatrices re-located as the trajectory proceeds in time. At $t=0$ these separatrices enclose a “corridor” of initial conditions from which only the system with Tregs recovers. This corridor widens from 30 units of $E_n$ at $t=0$ to 52 units by the end of the window shown, and stays open at 53 units thereafter (Supplementary Fig. 1A shows only the first 1,000 time units for readability. We repeated the measurement at $t=1,000$ and $t=10,000$ along $E_n$ in 500 randomly chosen parameter sets from each branch, and the corridor remained open at both times wherever both boundaries could be located (data not shown, see Methods)). A corridor at a later time has a similar interpretation to that at $t=0$: a perturbation in $E_n$ that lands within the corridor would still lead to recovery with Tregs but to the high-burden attractor without them. The benefit of Tregs therefore extends beyond the initial injury, providing a margin against further damage both during convergence and after the system has reached its steady state. The brackets underneath Supplementary Fig. 1A denote the attractor each of the six trajectories (from three initial conditions) is assigned to.

Supplementary Fig. 1B and 1C plot the rescue gap against the additional displacement tolerated at t=0 for each of the five state variables (and $P_{LP}$ for the pathogenic branch), for every parameter set whose gap exceeds the step size of the bisection (0.078 units of $E_h(0)$). In the sterile branch, parameter sets with a larger rescue gap have a larger displacement along every variable (Spearman $\rho \approx 0.94$; Supplementary Fig. 1B), meaning that the basin does not widen along one axis at the expense of another but widens along every axis at once. In the pathogenic branch the coupling holds for the two debris variables and for the pathogen itself, $E_a$, $E_n$, and $P_{LP}$ ($\rho=0.89$), and loosens for $M_1$, D, and R ($\rho=0.77$, 0.70 and 0.55; Supplementary Fig. 1C), indicating that the basin widens more independently across dimensions.

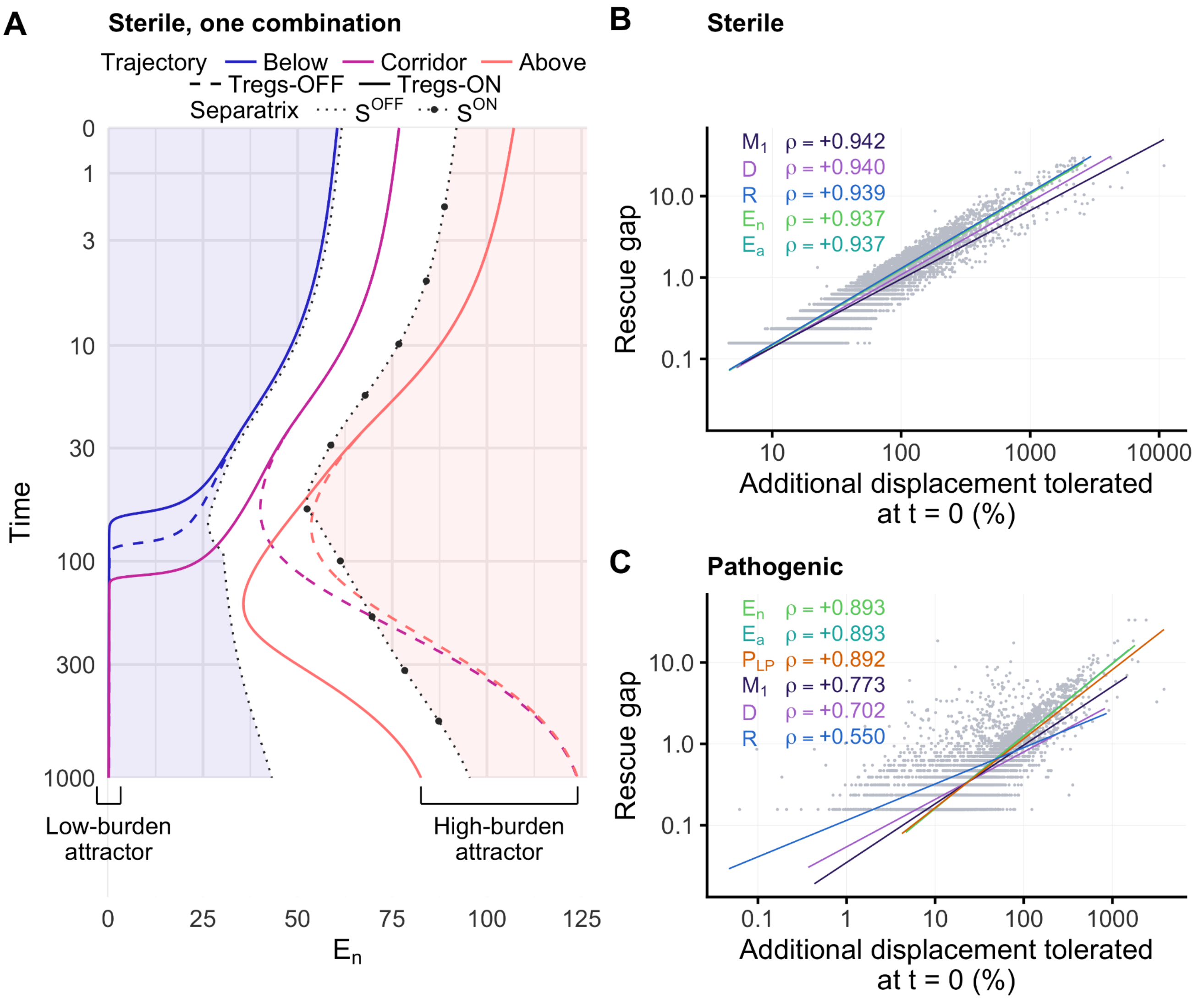



**Supplementary Figure 1. Tregs push the basin boundary outward, and the extra displacement they allow grows with the rescue gap. (A)** One sterile parameter set that is bistable both with Tregs (Tregs-ON) and without them (Tregs-OFF). Three initial conditions, identical except for their necrotic load $E_n$, are each run with Tregs-ON (solid) and Tregs-OFF (dashed), giving six trajectories. $E_n$ is on the horizontal, linear axis; time runs downward on a reversed, pseudo-logarithmic axis. Trajectories are colored by where their initial $E_n$ lies relative to the corridor between the two basin boundaries: below it (dark blue), inside it (magenta) or above it (coral). At each time, the shading shows a cross-section of the basins along $E_n$, recomputed from the state the system has reached by then (Methods). Black dotted curves mark where the outcome switches along this cross-section (the separatrices), without Tregs ($S^{OFF}$) and with Tregs ($S^{ON}$, with markers). Blue shading marks $E_n$ values from which the system reaches the low-burden attractor both with and without Tregs, and pink shading marks those from which it reaches the high-burden attractor in both cases. The brackets group the trajectories by their attractor. The white corridor between $S^{OFF}$ and $S^{ON}$ holds the $E_n$ values from which only the system with Tregs reaches the low-burden attractor. Note that the shading is a one-dimensional cross-section through a thirteen-dimensional state space, drawn for the below trajectory of each system (Tregs-ON and Tregs-OFF). At $t=0$ all three initial conditions lie on that cross-section, so the bands apply to each of them. After $t=0$ only the below trajectories remain on this cross-section, so the position of the other two relative to the bands does not indicate which basin they are in. The above trajectories, for example, run inside the corridor at later times yet still reach a high-burden attractor. **(B, C)** The rescue gap, defined by the extra initial damage tolerated with Tregs, plotted against the extra displacement tolerated with Tregs at $t=0$ along $E_a$, $E_n$, $M_1$, R, D, and $P_{LP}$ in the pathogenic branch, for **(B)** sterile and **(C)** pathogenic parameter sets in the Treg-help class. Both axes are on a log scale. Gray points are a random sample of 9,000 measurements pooled over all state variables, and lines show least-squares fits for each variable. Labels give the Spearman correlation $\rho$ for each variable. In sterile parameter sets the correlation is equally strong for all state variables ($\rho \approx 0.94$), so Tregs shift the boundary outward as a whole rather than along a single direction. In pathogenic parameter sets the correlation remains strong for the debris variables and the pathogen ($E_n$, $E_a$, $P_{LP}$; $\rho \approx 0.89$) but weakens for $M_1$, D and R, indicating that the basin widens more independently across dimensions.

### Experimental strategies for testing the effects of phenotypic stability and antigen discrimination

The distinct effects of phenotypic stability and antigen discrimination predicted by our model could be tested experimentally by independently perturbing these two capacities and measuring the resulting Treg benefit. Neither capacity has yet been systematically varied in this way. However, a perturbation suitable for testing the stability arm already exists: a cis-regulatory deletion at the Foxp3 locus compromises maintenance of Foxp3 expression without affecting its induction or the rest of the Treg transcriptome, and Tregs that lose Foxp3 across division fail to control effector responses[1,2]. Building on these experiments, one could reconstitute a Treg population with controlled ratios of destabilized and wild-type cells. Measuring suppression at each ratio would reveal whether regulatory benefit declines gradually or abruptly as the proportion of destabilized Tregs increases. For the specificity arm, direct manipulation of TCRs could also affect Foxp3 induction and maintenance[1,2], so the perturbation would need to target the antigens instead. In our model, antigen discrimination capacity determines how accurately Tregs perceive the relative abundance of commensal and pathogenic antigens. Reducing this parameter introduces random errors into activation, causing Tregs to occasionally respond in the wrong antigenic context while leaving their regulatory phenotype and suppressive machinery intact. Experimentally, this could be tested by engineering microbes to express defined epitopes of the opposite class (pathogenic vs. commensal) at controlled levels while leaving the Treg compartment intact. In mucosal sites, this would take the form of pathogens carrying commensal epitopes or vice versa, introducing ambiguity in the antigenic landscape.

### When Tregs are harmful

This section describes the circumstances in which the inclusion of Tregs worsens the infection outcomes rather than improving them, and explores modifications to the Treg response to reverse this detrimental effect.

We judge the effect of Tregs on the low-burden attractor by the change in the total burden, $b = \sqrt{(K_E - E_h)^2 + {P_{LP}}^2}$, and classify a parameter set as “Treg-harm” when Tregs raise that burden by more than one unit. Harm defined in this way is only observed in the pathogenic branch. In the sterile branch, where the total burden reduces to epithelial injury, Tregs either leave epithelial health unchanged or improve it. In the pathogenic branch, 2,922 of the 52,108 parameter sets belong to the Treg-harm class, 1,742 of which remain bistable with Tregs and 1,180 of which are left with the low-burden attractor alone (monostable). As elsewhere in this work, we do not read these counts as an indication of how likely such a regime is, but only as the range of outcomes the model can reach. The amount by which the low-burden attractor is raised with Tregs has a median of 3.97 units, an interquartile range of 1.95 to 11.17 and a range of 1.00 to 75.83, so the effect is not confined to parameter sets sitting just past the one-unit tolerance.

Supplementary Fig. 2 shows what these parameter sets look like at the level of the fixed points, and the comparison with the Treg-help class is instructive because one of the two benefits we described there is still present. Where the system stays bistable with Tregs, the damage threshold still moves, so that the low-burden attractor becomes reachable from levels of initial injury that would otherwise lead to the high-burden one; where it becomes monostable, the high-burden attractor is no longer reached from any level of initial injury at all (Supplementary Figs. 2A, 2B). The rescue gap is distributed much as in the pathogenic help class, only smaller: 65.7% of the gaps are exactly zero, 34.0% are positive and reach 17.1 units of initial epithelial health, and four are −0.078, one bisection step below zero (Supplementary Fig. 2E). What differs is the attractors the systems converge to. The total burden of the low-burden attractor is higher with Tregs in every one of the 1,742 harmed parameter sets that stay bistable and in every one of the 1,180 in which only the low-burden attractor remains (monostable) (Supplementary Figs. 2C, 2D). Whatever is gained in epithelial health at the low-burden attractor is outweighed by the residual pathogen load that drives the total burden higher.

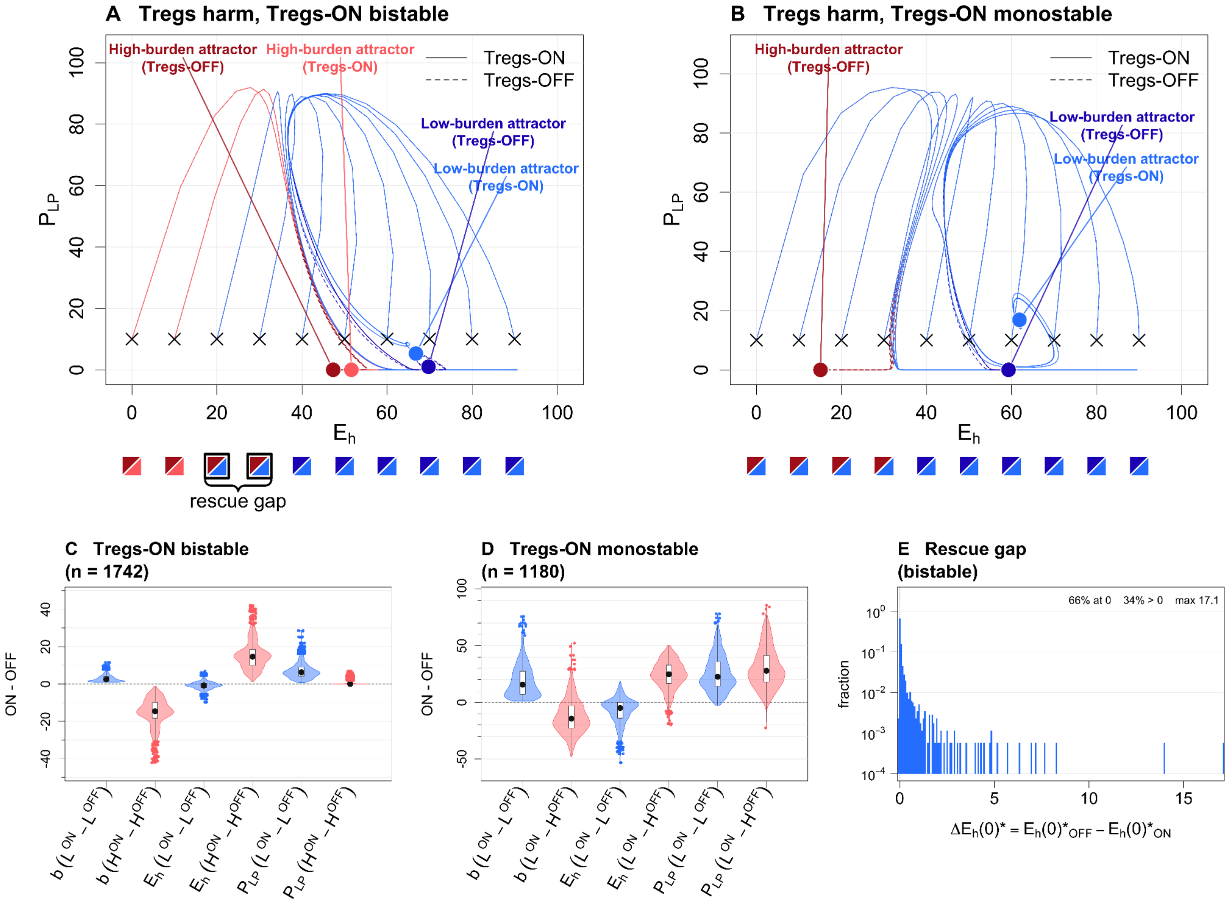


**Supplementary Figure 2. In the pathogenic branch where Tregs harm, Tregs still lower the damage threshold or remove the high-burden attractor, but the low-burden attractor they lead to carries a higher total burden.** As in Extended Data Fig. 2A, 2B for the phase portraits **(A, B)**, and as in Extended Data Fig. 1 for the attractor shifts and the rescue gap **(C–E)**, for the 2,922 pathogenic parameter sets in which Tregs raise the total burden of the low-burden attractor by more than 1. **(A)** The example that is bistable with Tregs (rescue gap 17.11). **(B)** The example that is monostable with Tregs. The phase portraits are drawn in the ($E_h$, $P_{LP}$) plane, and line styles, colors, split squares and black outlines are as in Fig. 3. **(C, D)** Shift of the attractors with Tregs (Tregs-ON minus Tregs-OFF), in total burden (b), in $E_h$ and in lamina-propria pathogen ($P_{LP}$), for the 1,742 parameter sets that stay bistable with Tregs **(C)** and the 1,180 in which only the low-burden attractor remains (monostable) **(D)**. In both panels the total burden of the low-burden attractor is higher with Tregs in every parameter set. **(E)** Rescue gap for the bistable parameter sets, binned on the bisection lattice as in Extended Data Fig. 1: 65.7% of gaps are exactly 0 and 34.0% are positive, up to 17.1, and four are −0.078, one bisection step below zero.

To understand how Tregs can worsen infection outcomes, we examine the pathogen dynamics in the Treg-harm parameter sets. Without Tregs, pathogen load peaks at a median time of 9.69 and subsequently reaches a minimum at a median time of 69.8. In 246 parameter sets, the pathogen is eventually driven to extinction (median time 852; interquartile range 300–2,213). However, as pathogen load declines and homeostatic signatures become relatively more abundant, Treg-mediated suppression reduces macrophage activation before pathogen clearance is complete, potentially allowing the remaining pathogens to persist. This effect is illustrated in Supplementary Fig. 3A, which compares pathogen trajectories with and without Tregs for 250 randomly selected parameter sets from each of the Treg-help and Treg-harm classes. In the Treg-harm class, the pathogen reaches extinction by $t=12,000$ in 16.4% of simulations without Tregs, compared with only 1.2% with Tregs. The difference is smaller in the Treg-help class (28.8% versus 20.8%, respectively). Thus, Tregs can compromise pathogen control by suppressing macrophage activity before clearance is complete, allowing infections that would otherwise be eliminated to persist at a higher load.

We next investigate whether Treg-mediated harm can be prevented by modifying the timing or strength of suppression. We test four interventions: delaying Treg induction by d, reducing $\tau_{10}$ (the rate at which Treg-derived signals deactivate $M_1$), increasing $\tau_{t,d}$ (the rate of spontaneous Treg deactivation), or reducing $\tau_{t,a}$ (the rate of Treg activation). For each intervention, we use bisection to identify the minimum change required to shift a parameter set from Treg-harm to Treg-neutral or Treg-help.

Interventions are tested on 1,745 of the 2,922 pathogenic Treg-harm parameter sets (1,153 monostable and 592 bistable with Tregs). Delaying activation is effective in only 189 of these 1,745 harmed parameter sets, all of which eliminate the pathogen without Tregs (Supplementary Fig. 3B). In contrast, none of the 1,499 parameter sets in which the pathogen persists without Tregs can be moved out of the Treg-harm class by delaying activation for up to 2,400 time units. Where delaying activation is effective, the minimum required delay $d^*$ closely tracks the time at which the pathogen load is at its minimum ($t_{dip}$) without Tregs (Spearman $\rho=0.99$), with a median $d^*/t_{dip}$ ratio of 0.91 (interquartile range 0.82–0.95). At this delay, the pathogen load in the Tregs-OFF system is already near extinction (median $7.6 \times 10^{-11}$), indicating that delaying suppression is beneficial only when the innate response can eliminate the pathogen before suppression takes effect.

In contrast, modifying any of the three Treg rate constants prevents harm in nearly all parameter sets (Supplementary Fig. 3C). Reducing $\tau_{10}$, increasing $\tau_{t,d}$, or reducing $\tau_{t,a}$ shifts 98.97%, 96.22%, and 96.33% of harmed parameter sets to Treg-neutral or Treg-help, respectively, at median fold changes of 3.56, 4.63, and 4.62 relative to their original values. Moreover, among the 1,499 parameter sets in which the pathogen persists without Tregs, these interventions achieve Treg-help in 499, 492, and 493 parameter sets, respectively, whereas delaying induction achieves none. The nearly identical responses to changes in $\tau_{t,d}$ and $\tau_{t,a}$ reflect their shared influence on the Treg set point, which depends only on their ratio. Thus, reducing the effective strength of Treg-mediated suppression can prevent harm even when delaying its onset cannot.

Together, these results suggest that Treg-mediated harm depends on both the strength and timing of suppression. Because the Treg rate constants are sampled randomly rather than optimized for suppressive function, some parameter sets produce excessive suppression relative to the pathogen burden. Weakening suppression through any of the three rate constants prevents harm in nearly all parameter sets, whereas delaying induction without changing its strength is effective only when the innate response can eliminate the pathogen on its own, and only when suppression is delayed until near the time of elimination.

This distinction also relates to the role of antigen discrimination examined in the main text. In our model, Treg activation responds to the relative abundance of homeostatic and pathogenic signatures rather than to complete pathogen clearance. Consequently, suppression can become effective while pathogens remain, potentially preventing their elimination and allowing the infection to persist. Treg-mediated harm therefore arises not from the presence of a regulatory population itself, but from suppression that is too strong or begins too early relative to the course of infection. Importantly, because the parameter space is not constrained by empirical data, these findings illustrate possible outcomes of the model rather than their expected frequency in biological systems.

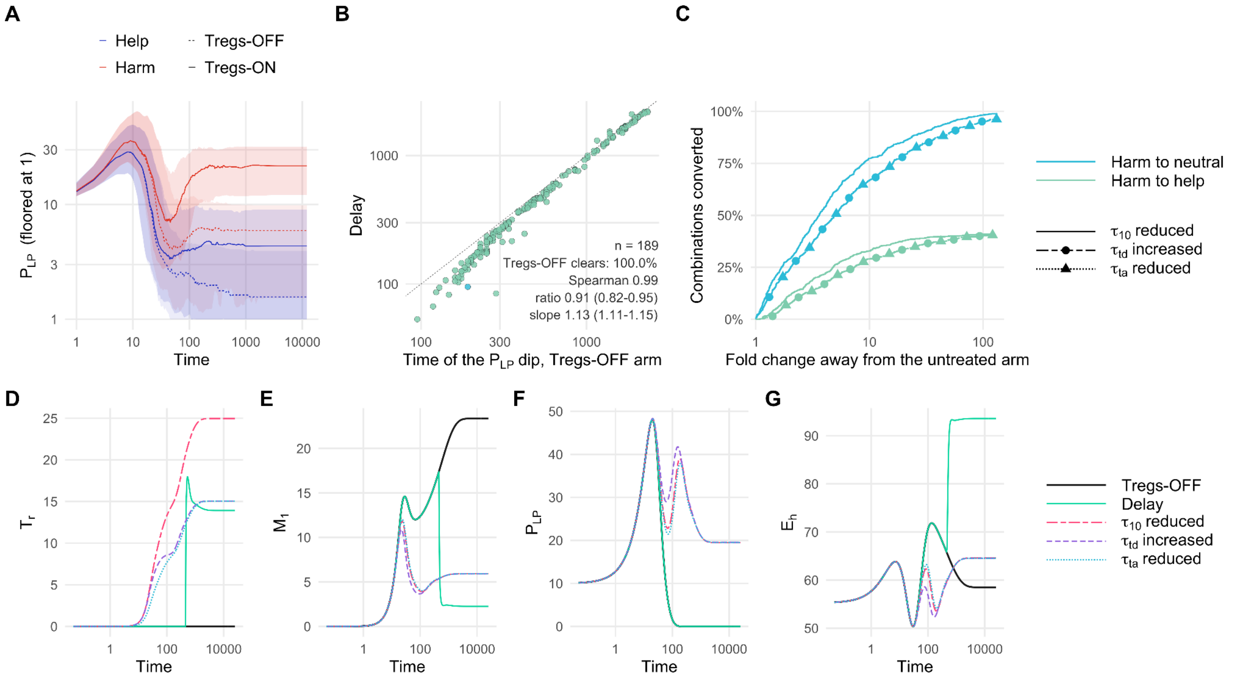


**Supplementary Figure 3. Delaying Treg induction prevents harm only when the pathogen can be eliminated without Tregs, whereas reducing the strength of suppression prevents harm in most parameter sets.** **(A)** Pathogen load ($P_{LP}$) over time for 250 randomly selected parameter sets from each of the Treg-help (blue) and Treg-harm (red) classes, simulated with (solid lines) and without Tregs (dotted lines) from identical initial conditions. Lines represent medians and bands indicate interquartile ranges across parameter sets. Pathogen loads below 1 are displayed at 1 for visualization. **(B)** For the 189 Treg-harm parameter sets in which delaying Treg induction prevents harm, the minimum effective delay ($d^*$) is plotted against the time at which the pathogen load is at its minimum without Tregs ($t_{dip}$). Both axes are logarithmic, and the dashed line indicates equal times. Of these parameter sets, 188 become Treg-help (green) and one becomes Treg-neutral (cyan). The minimum effective delay closely tracks the time of the pathogen load minimum (Spearman $\rho=0.99$), with a median $d^*/t_{dip}$ of 0.91 (interquartile range 0.82–0.95). **(C)** Cumulative percentage of the 1,745 Treg-harm parameter sets in which harm is prevented (blue) or converted to Treg-help (green), as a function of the fold change in each Treg rate constant. Three interventions are compared: reducing $\tau_{10}$ (solid lines), increasing $\tau_{t,d}$ (circles), and reducing $\tau_{t,a}$ (triangles). For each intervention, the minimum effective change is determined by bisection. **(D–G)** Representative time courses of activated Tregs ($T_r$), activated macrophages ($M_1$), pathogen load

($P_{LP}$), and epithelial health ($E_h$) for one Treg-harm parameter set. The system without Tregs (black) is compared with four interventions, each applied at the minimum level required to achieve Treg-help: delaying induction by 451.2 time units, reducing $\tau_{10}$ to 0.60 of its original value, increasing $\tau_{t,d}$ by a factor of 1.87, or reducing $\tau_{t,a}$ to 0.53 of its original value.
